# Enhancer network remodeling sustains developmental transcriptional programs and reveals a CDK7 vulnerability in therapy resistant medulloblastoma

**DOI:** 10.64898/2026.12.10.772937

**Authors:** Kiara Smart, Dong Wang, Tian Liu, Julian Grandvallet-Contreras, Tzu Phang, Pradeep Bompada, Nathan Dahl, Rajeev Vibhakar, Bethany Veo

**Affiliations:** Department of Pediatrics, University of Colorado Anschutz Medical Campus, Aurora, CO, USA; Morgan Adams Foundation Pediatric Brain Tumor Research Program; University of Colorado Cancer Center, Aurora, CO, USA; Children’s Hospital Colorado, Aurora, CO, USA

**Author notes:** Co-Corresponding Authors. Bethany Veo, PhD University of Colorado Anschutz Medical Campus, Department of Pediatrics, 12800 e 19^th^ ave, p18-4402I, Aurora, CO, USA, Rajeev Vibhakar MD, PhD, University of Colorado Anschutz Medical Campus, Department of Pediatrics, 12800 e 19^th^ ave, P18-4103, Aurora, CO, USA.

**Keywords:** Group 3 medulloblastoma, WEE1 inhibitor resistance, enhancer connectivity, developmental plasticity, CDK7 inhibition

## Abstract

**Background:** Acquired resistance limits the therapeutic potential of targeting replication stress in MYC-driven Group 3 medulloblastoma, yet the adaptive mechanisms that sustain resistant cells remain poorly understood.

**Methods:** To examine the dependencies retained by cells that survive sustained therapeutic exposure by exploiting MYC-associated replication stress with the WEE1 inhibitor AZD1775. To define these mechanisms and associated vulnerabilities, we established models of resistance to AZD1775 and integrated transcriptomic and chromatin-contact profiling with analyses of recurrent patient tumors.

**Results:** These analyses revealed reprogramming toward a progenitor–photoreceptor transcriptional state that overlaps with the expression program enriched in recurrent patient tumors. Despite broad preservation of CTCF-associated chromatin domain organization, H3K27ac HiChIP revealed remodeling of enhancer interactions and regulatory hubs associated with developmental gene programs. A genetic screen identified CDK7 as a therapeutic vulnerability candidate. CDK7 inhibition, in combination with AZD1775, suppressed cell growth and self-renewal and increased apoptosis. Treatment with the CDK7 inhibitor THZ1 minimized RNA polymerase II occupancy at distal regulatory elements, collapsing the resistant gene expression program.

**Conclusions:** These findings demonstrate that WEE1 inhibitor resistance is associated with developmental reprogramming and enhancer remodeling within a conserved chromatin architecture, while retaining a therapeutically exploitable dependence on CDK7-regulated transcription.

**Key Points:**

- Acquired resistance to the WEE1 inhibitor AZD1775 drives developmental reprogramming of gene expression.
- Enhancer networks are remodeled to support resistant transcriptional programs.
- CDK7 inhibition suppresses resistance-associated transcription.

**Importance of the Study:** Genomic studies of recurrent medulloblastoma have shown substantial clonal divergence between primary and recurrent tumors. Prior, studies in other cancers have established that chromatin-dependent transcriptional plasticity can permit survival during drug exposure and facilitate the emergence of persistent resistant populations. This study identifies convergent changes in enhancer accessibility and connectivity at loci associated with neural and cerebellar precursor programs in therapeutically resistant cell populations, supporting a link between regulatory remodeling and the developmental plasticity of resistant cells. Our findings establish that CDK7 inhibition suppresses Pol II occupancy at enhancer-associated distal regulatory elements linked to developmental and resistance-associated genes. These results suggest that CDK7-dependent transcription maintains an adaptive cellular state associated with resistance to WEE1 inhibitors, implicating CDK7 inhibition as a therapeutically exploitable weakness in resistant medulloblastoma.

## INTRODUCTION

Medulloblastoma is the most common childhood malignant brain tumor and comprises four molecularly distinct subgroups (WNT, SHH, Group 3, and Group 4) with variable outcomes^1^. Group 3 tumors, particularly those with MYC amplification, are aggressive, prone to metastasize, and recur^2–5^. Despite intensive multimodal treatment (surgery, chemotherapy, and craniospinal irradiation), outcomes following recurrence remain poor^6^. Tumor cells can adapt to treatment, allowing resistant populations to survive and drive relapse^7,8^. Single-cell studies have identified malignant states associated with cerebellar progenitor and neuronal differentiation^9–11^, suggesting that developmental identity and genotype shape treatment response. Additionally, chromatin-regulated transcriptional states are linked to the emergence of therapeutically resistant subpopulations^12^. Thus, defining the regulatory programs that support the survival of medulloblastoma cells may reveal strategies for durable disease control.

MYC-driven Group 3 medulloblastoma exhibits elevated replication stress and depends on cell-cycle checkpoints to maintain genomic integrity; WEE1 restrains CDK activity. We previously showed that WEE1 is elevated in medulloblastoma and the WEE1 inhibitor AZD1775 cooperates with gemcitabine to suppress proliferation, induce apoptosis, and inhibit tumor growth in preclinical models^13^. These findings support targeting replication-stress tolerance. However, adaptation to sustained checkpoint inhibition raises questions about whether cells undergo broader changes in cellular identity and transcriptional regulation that permit continued survival. The transcriptional identity of medulloblastoma is maintained by subgroup-specific enhancer networks, including circuitry associated with lineage-defining transcription factors^14^. Whether acquired resistance reorganizes these enhancer networks and whether resistant cells retain specific regulatory dependencies are unknown^15^.

Here, the transcriptional and chromatin features of acquired AZD1775 resistance in Group 3 medulloblastoma are investigated. By integrating resistant-cell models with gene-expression profiling, chromatin-contact mapping, and analyses of matched primary and recurrent patient samples, we identify changes in developmental transcriptional programs and remodeling of enhancer-associated contacts within a broadly preserved domain framework. We identify CDK7 as a candidate mediator of resistance, and CDK7 inhibition, in combination with AZD1775, alters RNA polymerase II occupancy and photoreceptor-related expression, linking this response to altered transcriptional regulation. These findings demonstrate that acquired resistance to WEE1 inhibition is accompanied by developmental and enhancer-associated transcriptional adaptation while retaining a therapeutically exploitable dependence on CDK7-regulated transcription, providing a rationale for targeting the regulatory programs that sustain resistant medulloblastoma cells.

## MATERIALS AND METHODS

### Patient Consent

Human MB samples were previously collected and viably banked at the time of surgery at Children’s Colorado with informed written consent from the parents or legally authorized individuals (COM-IRB 95-500) over a 10-year period.

### Cell Culture

D425 (RRID: CVCL_1275) and D458 (RRID: CVCL_1161) cell lines were kindly provided by Dr. Darell D. Bigner (Duke University Medical Center, NC). MED411FH was purchased from the Brain Tumor Resource Laboratory of Seattle Children’s Research Institute (SCRI). Cells were cultured as previously described^16^. The D458AZDR and D425AZDR resistant cell lines were grown in the lab and made resistant by periodically adding 250nM AZD1775 to media.

### Compounds

THZ1 (Cat #9002215) was purchased from Cayman Chemical. AZD1775 (HY-10993) and Abemaciclib (HY-16297A) were purchased from MedChem Express. Chemical compounds were diluted in dimethyl sulfoxide (DMSO) to a 10 mM stock concentration. Working concentrations were then diluted in serum-free media.

### Western Blot

Cells were lysed in RIPA buffer supplemented with an EDTA-free protease inhibitor (Roche). Lysate was resolved on a 4-20% SDS-PAGE gel (Bio-Rad). Primary antibodies and secondary antibodies are listed in Supplementary Methods. Blots were imaged with a Syngene GBox Chemi-SL1.4 gel documentation system.

### Neurosphere Growth Assays

Cells were seeded at 1,000 cells per well in 96-well plates containing neurosphere growth media. AZD1775 was added at increasing concentrations, 0 nM -1 μM. Each cell line was plated in triplicate. For combination treatment, THZ1 was maintained at a fixed concentration of 2.5 nM, while AZD1775 was added at the same increasing concentrations. Cell confluence was assessed and quantified using the IncuCyte S3 2019A software (Essen BioScience).

### Extreme limiting dilution assay

Cells were seeded in a 96-well ULA round-bottom tissue culture plate in serum-free media at 1 cell/well, 10 cells/well, and 100 cells/well. ELDA software (http://bioinf.wehi.edu.au/software/elda/) was used to calculate the comparative self-renewal potential of cells.

### Flow cytometry and Analysis

*ALDEFLUOR:* Cells were resuspended at 1×10 cells/mL in ALDEFLUOR assay buffer. Staining with ALDEFLUOR reagent followed the manufacturer’s instructions (STEMCELL Technologies, ALDEFLUOR™ Kit, Cat#01700). Viable cells were counterstained with Draq5™ (eBioscience™). *Annexin V Assay:* Cells were washed with cold PBS, resuspended at a density of 1 × 10^6^ cells/ml containing Annexin-V-FITC conjugate (1:200) (BioVision, Mountain View, CA, USA) and propidium iodide (1:500) (Sigma-Aldrich). All flow cytometric analyses were performed using the CytoFLEX Flow Cytometer, with 10,000 events collected per sample. Gating and data analysis were conducted using FlowJo Software.

### RNA Sequencing and Analysis

RNA was extracted using RNeasy Plus RNA kit (QIAGEN). Sample purity was assessed via Qubit. Samples were then subjected to library construction and sequencing using a NovaSeq 6000 (paired-end, 150bp reads). RNA-seq reads were aligned to hg38. DESeq2 was used for differential gene expression analysis. GSEA was done using MSigDB (gsea-msigdb.org).

### HiChIP Sequencing and Analysis

CTCF and H3K27ac HiChIP samples were generated for D458 parental and its AZD-resistant derivative, with two biological replicates per condition, using the Arima-HiC+ kit (A101020, Arima Genomics) as per the manufacturer’s protocol. Libraries were prepared with Accel-NGS 2S plus DNA Library kit and Indexing reagents (21024, Swift Biosciences). Sequencing was performed on the Illumina NovaSeq 6000 platform. Detailed processing is provided in Supplementary Methods.

### CUT&RUN and ChIP Sequencing and Analysis

D458 and D458AZDR cells were exposed to 200nM AZD and THZ1 5nM for 48hrs. 5×10^5^ cells were collected for analysis by CUT&RUN (EpiCypher, CUTANA™, CUT&RUN Kit Version 4 #14–1048) per the manufacturer’s instructions. Antibodies provided in supplementary methods. The library prep was performed with the CUTANA™ CUT&RUN Library Prep Kit from Epicypher (#14-1001-48s1). *Chromatin Immunoprecipitation:* Cells were collected at 1×10^6^ cells/IP. Cells were washed with 1× PBS, cross-linked with 1% paraformaldehyde in PBS at RT, and quenched with 2.5 M glycine. Lysates were sonicated using the Diagenode Bioruptor®. ChIP-DNA was quantified using the Qubit® dsDNA High Sensitivity Assay kit (Thermo Fisher). Sequencing was performed on the Illumina NovaSeq 6000 platform. Detailed processing is provided in Supplementary Methods.

### Primary-tumor reference

Two Group 3 medulloblastoma primary tumors with in-situ Hi-C (291 M and 356 M contacts, hg19, MAPQ ≥ 30) were used as an external reference^17^. Union loop anchors were lifted hg38 → hg19 (UCSC chain; 99.9 % of anchors lifted, 99.6 % of loops retained after requiring both anchors on the same chromosome with span preserved to within 10 kb, median deviation 0 bp). The two tumors agree at r = 0.80.

### Statistical Analysis

All experiments were performed with at least three independent replications unless indicated. All data were collected in Excel, and GraphPad Prism 11 statistical software was used for analysis. The mean ± SD is graphed. P-values <0.05 were considered significant, where p-value<0.05 (*), p-value<0.01(**), p-value<0.001 (***), p-value<0.0001 (****).

## RESULTS

### WEE1 resistance in Medulloblastoma cells

Acquired resistance to cell-cycle checkpoint inhibitors remains a significant barrier to effective treatment of aggressive cancers. To investigate these adaptive mechanisms, we established models of acquired resistance to the WEE1 inhibitor AZD1775. Parental D458, D425, and MED411 cells exhibited initial AZD1775 IC50 values of 66, 140, and 82 nM. Continuous drug exposure generated resistant derivatives, with a > 2.5-fold increase in AZD1775 tolerance (Figure 1A, B; Supplementary Figure 1A–C). To characterize the transcriptional changes associated with acquired resistance, we performed RNA sequencing of parental and resistant D458 and MED411 cells. Differential expression analysis identified 743 upregulated and 1,681 downregulated genes in resistant D458 cells, compared with 1,619 upregulated and 2,312 downregulated genes in resistant MED411 cells (Figure 1C,E ; Supplementary Figure 1D).

**Figure 1.**
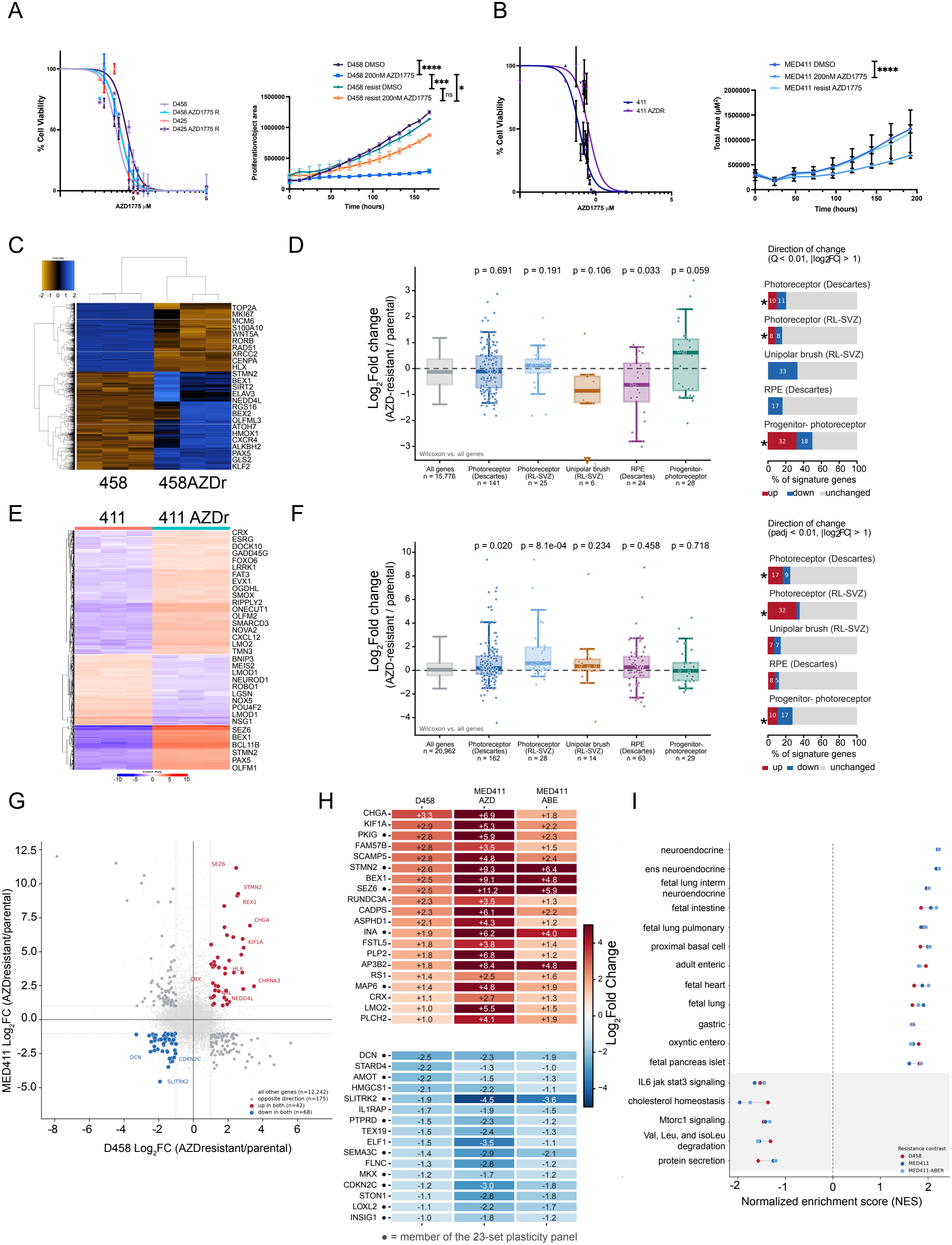
Establishing therapeutic resistance in Group 3 MB. **A.** Drug dose curve against AZD1775 measuring cell viability. D458∼60nM, D458 AZDR∼120nM, D425∼130nM, D425AZDR∼330nM. (right) Neurosphere growth assay displays resistant cell growth and is undeterred by the presence of 200nM AZD1775. D458 DMSO vs D458 200nM AZD1775, P<0.0001, ****; D458 resist DMSO vs D458+200nM AZD1775, P=0.0001, ***; D458 resist DMSO vs D458 resist + 200nM AZD1775, NS; D458+200nM AZD1775 vs D458 resist + 200nM AZD1775, P=0.0155, *. **B.** Drug dose curve against AZD1775 in MED411∼82nM IC50, and MED411 AZDR cells∼330nM IC50. (right) Neurosphere growth assay: MED411 200nM AZD1775 and MED411 AZDR-resistant cells. MED411 DMSO vs MED411+200nM AZD1775, P<0.0001, ****. **C.** Gene expression heatmap from resistant D458 AZDR and parent D458, downregulated n= 743, upregulated n=1681. **D.** D458 Box plot: Log2 Fold Change increases in Progenitor Photoreceptor Signature. **E.** Gene expression heatmap for MED411 AZDR and MED411 parent; downregulated n=2312, upregulated n=1619 genes. **F.** MED411 Box plot: Log2 Fold Change increases the RL-SVZ photoreceptor signature and Photoreceptor signature (Descartes). **G.** Comparison between AZD-resistant MED411 and AZD-resistant D458 displays a 110-gene core. **H.** 77 gene core between AZDR cells and Abemaciclib resistance. **I.** Agreement in all three resistant cell lines in Gene Set Enrichment.

Given the emerging role of developmental plasticity in medulloblastoma progression and recurrence, we examined whether acquired resistance to WEE1 inhibitors was accompanied by a shift in cellular identity. Transcriptional profiles were compared with developmental signatures associated with Group 3 and Group 4 MB, including photoreceptor, retinal pigment epithelium (RPE), and unipolar brush cell programs, as well as the progenitor–photoreceptor signature recently identified in recurrent Group 3 MB^16,18^. Notably, resistant D458 cells showed enrichment of hypoxia-associated genes and the recurrent progenitor–photoreceptor signature, paralleling the developmental reprogramming observed in patient tumors at recurrence (Figure 1D; Supplementary Figure 1G,H). MED411-resistant cells exhibited enrichment of the photoreceptor developmental program (Figure 1F). Comparison of the two resistant models identified a core set of 110 commonly upregulated genes enriched for pathways involved in AKT–mTOR signaling and synaptic plasticity (Figure 1G; Supplementary Figure 1E).

To determine whether this transcriptional adaptation was specific to WEE1 inhibition or reflected a broader response to cell-cycle checkpoint disruption, we independently generated MED411 cells resistant to the CDK4/6 inhibitor abemaciclib. Remarkably, 77 of the 110 genes comprising the AZD1775 resistance-associated core were also upregulated in abemaciclib-resistant cells, indicating substantial correspondence in the transcriptional response to these mechanistically distinct inhibitors (Figure 1H; Supplementary Figure 1C). Across the three resistant models, transcriptional changes were consistent with a transition from a stem-like tumor cell state toward a neuroendocrine/endothelial-associated program, accompanied by reduced expression of sterol biosynthesis pathways (Figure 1H,I). Among the shared upregulated genes were BHLHE40, NRL, CRX, TEAD1, BEX1, and SEZ6, which have established roles in developmental identity, cellular plasticity, metabolic regulation, and chromatin-associated processes^19^. Together, these findings suggest that resistance to cell-cycle checkpoint inhibition in Group 3 MB reflects a convergence of developmental and transcriptional adaptations that partially recapitulate the cellular states observed in recurrent disease.

### Therapeutic resistance preserves global TAD organization while altering local CTCF-mediated chromatin interactions

The acquisition of therapeutic resistance in medulloblastoma is associated with developmental reprogramming and the emergence of progenitor-like cellular states. Consistent with these observations, our transcriptomic analysis of AZD1775-resistant cells indicated altered expression of chromatin regulators, including components of the PRC2 complex and SUZ12 (Supplemental Figure 1G,H). However, our understanding of how these transcriptional adaptations accompany broader changes in three-dimensional chromatin organization during resistance remains unclear. Thus, the CTCF-anchored contacts were profiled by HiChIP in AZD1775-resistant and parental cells to examine changes in chromatin looping and topologically associated domains (TADs) (Figure 2A).

**Figure 2.**
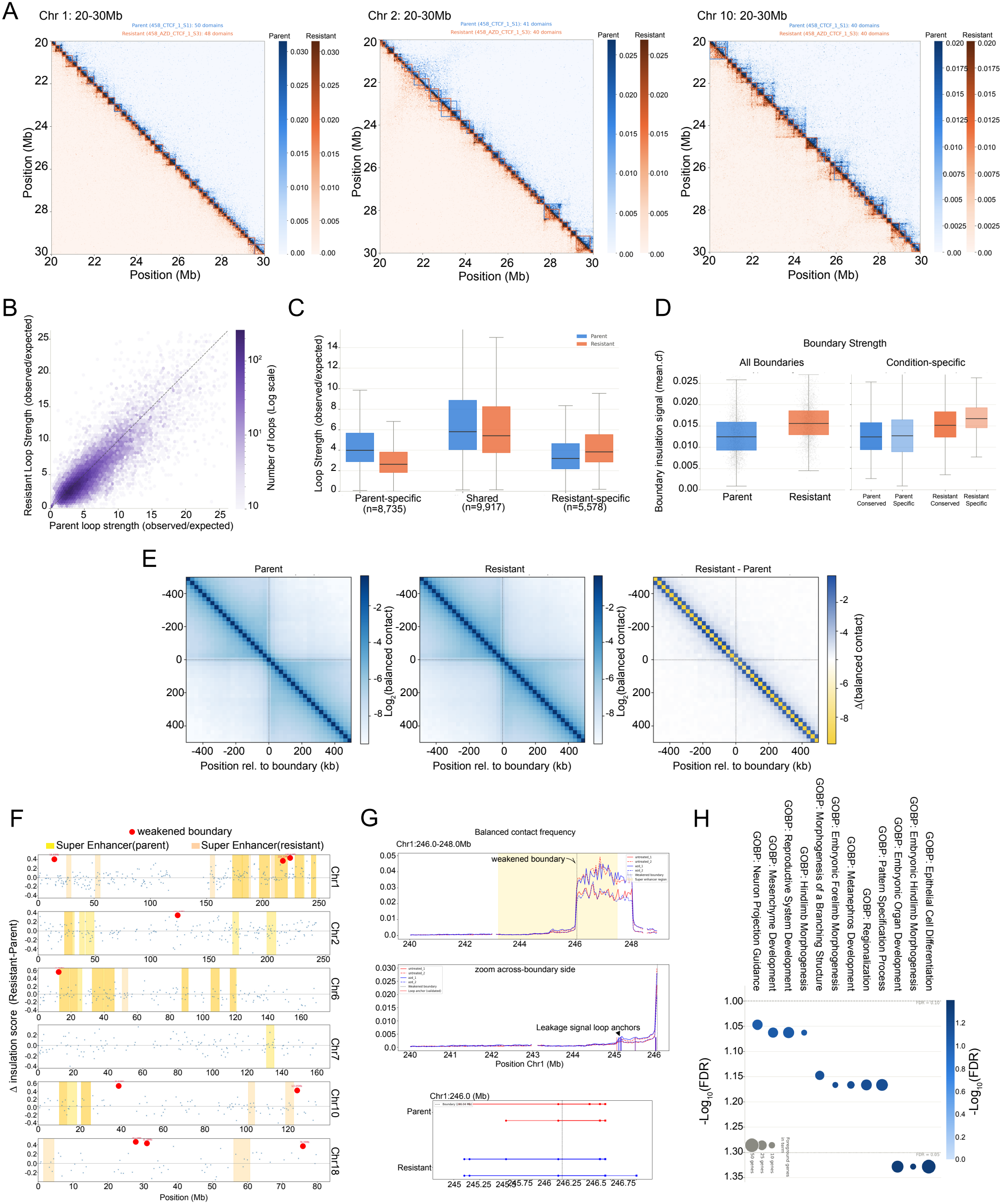
Preserved TADs display weakened boundary domains in resistant samples. **A.** Representative CTCF density contact maps for Chr1 Parent (blue) and resistant (orange), Chr 2, and Chr10. 20-30Mb window. Contact domains outlined in blue and orange. **B.** CTCF Loop strength genome-wide (n=24,230) from parent compared to resistant (observed/expected) compared to number of loops. Number of loops (Log color scale). 64% of parental loops show stronger. Wilcoxon rank, P< 1×10^−300^. **C.** Loop strength by Parent, Resistant, or present in both. **D.** CTCF boundary insulation in Parent compared to resistant. Genome-wide, P<1×10^−300^. (left). Boundary insulation conserved or specific. Only resistant-specific boundary insulation increases compared to conserved boundaries. P=1.4×10^−94^. **E.** Aggregate pile-up plot of boundaries in parent and resistant ±500kb window at 25kb resolution. N=406 boundaries. (left and middle). Change in balanced contact between resistant and parent. Blue=more contact in AZDR resistant. (right) **F.** Top-ranking chromosomal locations displaying boundary weakening in Resistant compared to Parent. Top 10 weakened boundaries (red dots) are shown within proximity to SE found in Parent (yellow) or in Resistant (Peach). **G.** Cross-boundary leakage, representative virtual 4C plot of Chr1:246Mb. Extended loop anchors pink (parent) and blue (resistant) bars. Weakened boundaries in dotted line. (below) Across-boundary anchors in the resistant cell (blue) are at a median distance of 887.5kb from the boundary. Compared to the parent (red), the median distance is 37.5 kb from the boundary. Circles: across-boundary anchors. Squares: domain side anchors near SE. Boundary, dotted line. **H.** CTCF loop anchor gene association pathway enrichment. Shared regions fold change 1.3-2, n=534 Loops, 923 foreground genes. Dot size=gene count. Dashed lines= FDR<0.10 and <0.05. One-sided hypergeometric test.

Genome-wide analysis revealed differences in the strength of CTCF-anchored chromatin interactions between parental and resistant cells. Among consensus loops, 64% exhibited greater contact strength in parental cells compared with 36% in resistant cells, with higher median observed-to-expected contact enrichment in parental cells (4.42 versus 3.87) (Figure 2B,C). Examination of differential interactions further identified reduced contact strength at resistance-associated loci, suggesting that acquisition of resistance is accompanied by a redistribution and weakening of selected CTCF-mediated interactions (Figure 2C). We examined whether these changes were associated with alterations in higher-order chromatin organization. Contact domains identified in parental and resistant cells were compared with reference Hi-C contact matrices from primary Group 3 MB tumors^17^. Analysis at 25- and 50-kb resolution demonstrated substantial conservation of TAD organization and boundary positioning, with approximately 15–20% of domains representing condition-specific calls (Supplementary Figure 2A, B). Despite this overall conservation, resistant cells exhibited fewer detectable domain boundaries and reduced insulation at a subset of loci, with resistant-specific boundaries showing significantly weaker insulation scores than those in parental cells (Figure 2D). Interestingly, aggregate peak analysis of CTCF-anchored interactions revealed a modest increase in overall contact enrichment in resistant cells despite the reduction in local boundary insulation (Figure 2E). Together, these findings indicate that acquisition of WEE1 inhibitor resistance does not result in widespread disruption of TAD architecture but is associated with selective changes in chromatin contact strength and boundary insulation.

To determine whether these structural changes were associated with regulatory regions, we examined the genomic distribution of weakened TAD boundaries. These were predominantly localized to chromosomes 1, 2, 6, 7, 10, and 18, with several occurring within gene bodies (Figure 2F, Supplementary Figure 2A,B). Given the potential for altered domain insulation to influence Enhancer-Promoter (EP) communication, we next examined the relationship between weakened boundaries and super enhancer (SE) regions. Among the 20 most significantly weakened boundaries, three were centered near SE at chr1:218.2 Mb, chr1:246.0 Mb, and chr6:12.9 Mb, while the remaining boundaries were located within approximately 1–2 Mb of SE regions (Figure 2F). We then assessed cross-boundary contact enrichment to determine whether reduced insulation permitted interactions to extend into adjacent chromatin domains. At the chr1:246 Mb locus, we observed limited cross-boundary contact leakage, suggesting that weakened insulation may permit localized extension of chromatin interactions without substantial disruption of the surrounding domain architecture (Figure 2G). Consistent with this possibility, analysis of differential loop anchors identified a modest gain of CTCF-associated interactions at genes involved in developmental patterning (Figure 2H, Supplementary Figure 1C).

### Enhancer interconnectivity supports developmental transcriptional programs in resistant medulloblastoma cells

Having established that WEE1 inhibitor resistance is associated with selective changes in CTCF-mediated interactions while preserving overall TAD organization, we next investigated whether alterations in enhancer connectivity contribute to the transcriptional reprogramming observed in resistant cells. We performed H3K27ac HiChIP in parental and AZD1775-resistant cells to characterize enhancer-associated chromatin interactions within regulatory domains. Initial analysis identified 10,453 loops in parental cells and 10,752 in resistant cells. Of these, 7,661 and 7,293 loops, respectively, were reproducible across biological replicates, including 6,176 shared loops, 1,485 parental-specific loops, and 1,117 resistant-specific loops (Figure 3A; Supplementary Figure 3A–C). Despite these differences in loop distribution, aggregate interaction strength was largely comparable between parental and resistant cells, suggesting that resistance is associated with redistribution of enhancer contacts rather than widespread changes in chromatin interaction strength.

**Figure 3.**
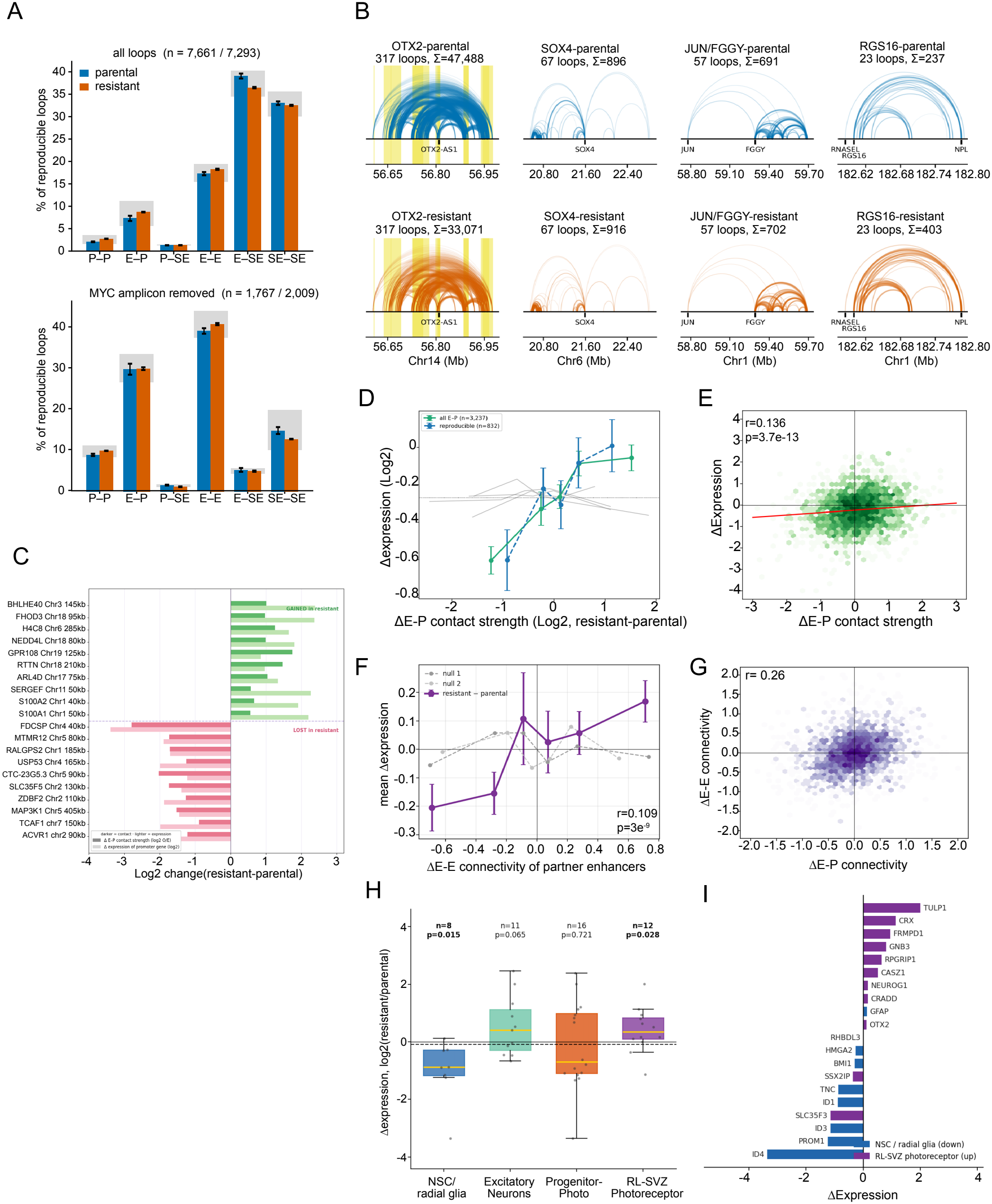
Elevated enhancer-enhancer community connectivity in resistant cells. **A.** Loops found in parental or resistant cell replicates. Grey band = cross-condition null. **B.** Loop ARC plots in parental and resistant cells. The number of Loops, Loop strength (ARC density), and connectivity summed normalized contacts (Σ). Per loop Log2 (O/E). The Top altered connective regions are shown. Reduced connectivity is shown for OTX2, while increased connectivity is shown for SOX4, JUN/FGGY, and RGS16. **C.** Concordant enhancer-promoter loop contacts with gene expression. Top 10 gained regions in resistant (green), and bottom lost in resistant (pink). Change in contact strength (Log2 observed/expected) in dark bars, and change in expression (Log2) in light bars. **D.** All E-P contacts n=3237, replicate E-P contacts n=832. Change in E-P contacts: Resistant compared to parental, with changes in gene expression. Grey = negative controls. **E.** Correlation plot of the change in E-P connectivity and change in expression. 2,812 loops and 1673 genes. r=0.136, P=3.7e-^13^. **F.** E-E connectivity increase in resistant vs. parental compared to average change in gene expression. r=.109, p= 3e^−9^. **G.** Correlation plot between the change resistant vs. parental in E-P connectivity and E-E connectivity. r=0.26. **H.** E-E community-associated genes: change in gene expression programs for NSC, Excitatory Neurons, Progenitor Photoreceptor, and RL-SVZ photoreceptor. Photoreceptor gene program significantly increases in resistant cells, whereas the neural stem cell/radial glia gene expression decreases**. I.** Change in gene expression from radial glia to photoreceptor. Log2 expression.

A prominent feature of the H3K27ac HiChIP data was the disproportionate contribution of the amplified MYC locus to genome-wide chromatin contacts. The chr8:120–140 Mb interval accounted for 46% of union loops, 64–74% of total contacts, and 77% of reproducible loops in both conditions (Supplementary Figure 3B–D). Given the substantial influence of MYC amplification on contact frequency, inclusion of this region in genome-wide analyses would disproportionately reflect amplicon-associated interactions and potentially obscure regulatory changes elsewhere in the genome. We therefore excluded the MYC amplicon from subsequent differential interaction analyses. This approach allowed us to resolve changes across the remaining enhancer landscape, although it necessarily excluded enhancer interactions associated with MYC itself.

We next classified H3K27ac-associated interactions by regulatory features: promoter–promoter (PP), enhancer–promoter (EP), enhancer–enhancer (EE), enhancer–super-enhancer (E-SE), and super-enhancer–super-enhancer (SE-SE) contacts. Across both conditions, approximately 30% of interactions involved EP contacts, 10% PP contacts, 40% EE contacts, 5% E-SE contacts, and 14% SE-SE contacts (Figure 3A). The overall distribution and aggregate strength of these interaction classes remained largely unchanged; clear differences emerged when individual regulatory classes were examined. SE–SE interactions were approximately 12-fold stronger than PP contacts, consistent with the extensive connectivity of SE-associated regulatory regions. Notably, SE-SE contact strength was reduced by 23% in resistant cells, with much of this reduction occurring at the OTX2 locus (Figure 3B).

To determine whether changes in enhancer connectivity were associated with altered transcription, we integrated differential EP interactions with RNA-seq data from parental and resistant cells. Changes in EP contact strength were concordant with differential gene expression (Figure 3C–E). In particular, increased EP interactions in resistant cells were associated with elevated expression of INSM1, BHLHE40, RXRG, NEDD4L, and KLF10, genes implicated in developmental regulation, cellular plasticity, and adaptive signaling.

Conversely, RICTOR, MAP3K1, MECOM, STAG1, and ACVR1 exhibited reduced EP connectivity accompanied by >1.5X decrease in expression (Figure 3C).

We then examined whether EE interactions, independent of direct promoter contacts, were similarly associated with changes in gene expression. Analysis of interconnected enhancer communities revealed that differential EE connectivity tracked with transcriptional changes in nearby genes, suggesting that the organization of enhancer networks may provide an additional layer of regulatory control beyond individual EP interactions (Figure 3F, G). To determine whether these enhancer communities preferentially involved transcriptional programs associated with resistance, we performed directed gene set enrichment analysis using developmental and functional signatures implicated in recurrent Group 3 MB. Among these programs, the photoreceptor/RL–SVZ signature showed the strongest association with highly interconnected enhancer communities, and genes associated with these enhancer networks were upregulated in resistant cells (Figure 3H, I).

### Regulatory hubs exhibit enhancer rewiring during therapeutic resistance

After linking enhancer connectivity to developmental transcriptional programs in resistant cells, we examined the connection with highly interconnected regulatory hubs. We performed gene regulatory coupling analysis using the criteria established by Breves et al.^20^. Within the non-amplified regulatory landscape, we identified 139 hyperconnected regulatory hubs encompassing 353 genes and accounting for 34% of all chromatin loops (Figure 4A). Despite the extensive connectivity of these regions, only 2.6% of the identified hubs contained a super-enhancer as defined by H3K27ac-based ROSE analysis (Figure 4B), indicating that highly interconnected regulatory networks are not necessarily restricted to conventional super-enhancer domains.

**Figure 4.**
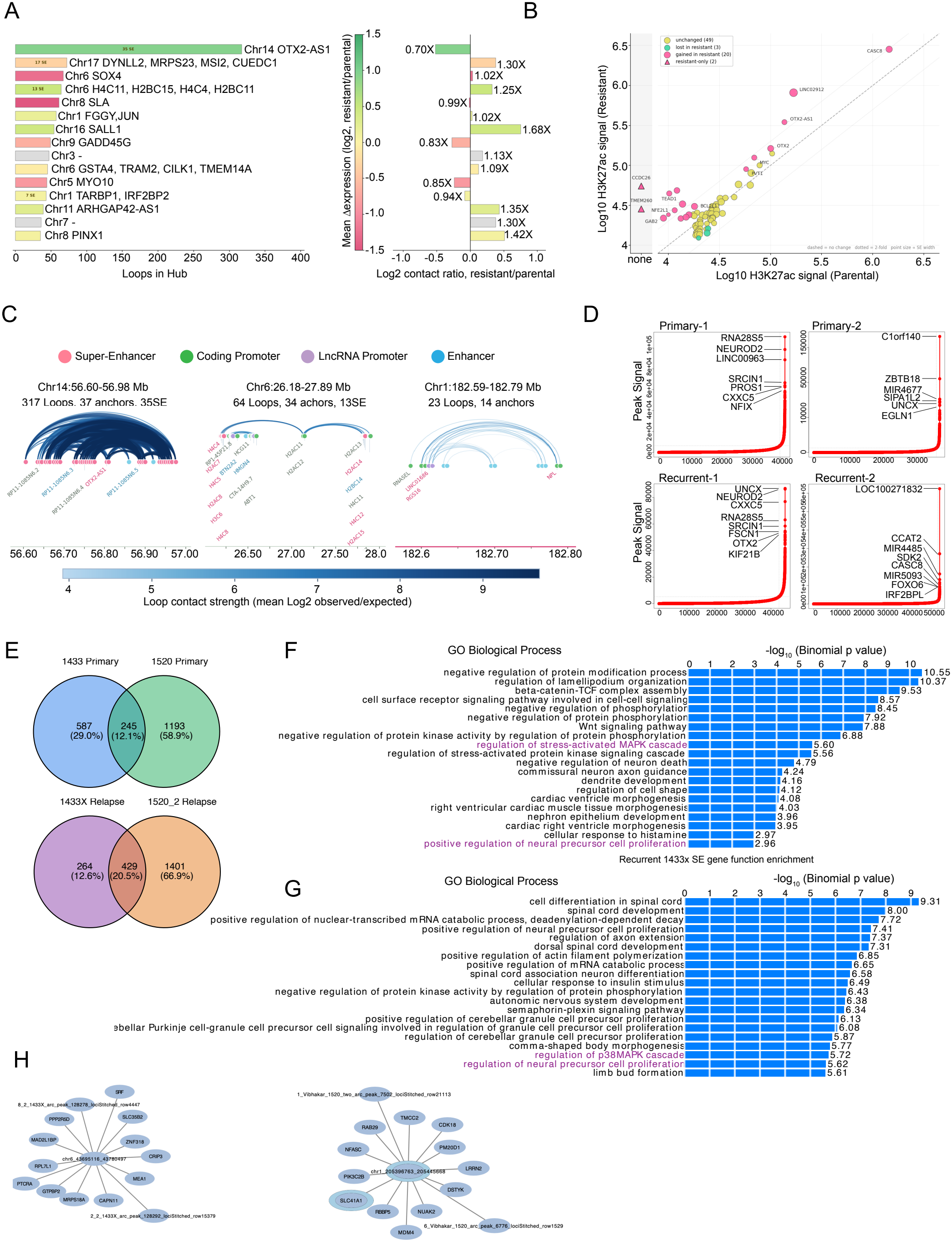
Patient recurrent tumors demonstrate parallel regulatory hubs. **A.** Top 15 regulatory gene expression hubs in resistant cells (left). The number of loops in the hub (x-axis) is shown against the mean change in expression (log2, resistant/parental) and corresponding change in Log2 loop contact ratio resistant/parental. color scale Green 1.5≥ ≤-1.5 Pink. **B.** Differential Super Enhancers as determined by ROSE, based on Log_10_ H3K27ac peak signal from Resistant and parental cells. Super enhancers that gained ranking in resistant cells (pink dots), found only in resistant cells (pink triangles), unchanged (yellow), or not found in resistant cells (green dots). **C.** ARC plot of the OTX2 regulatory hub, Histone regulatory hub, Chr 6:26.18-27.89 Mb, and enhancer-connected hub RGS16, Chr1:182.59-182.79 Mb. Super-enhancers-pink, coding promoter-green, enhancers-blue, lncRNA promoter-purple. Gene labels: Pink= upregulated gene, Blue= downregulated gene, gray= unchanged. Loop contact strength range: light blue 4 < >10; dark blue. **D.** Hockey stick plot of super-enhancers identified in patient primary and matching recurrent tumor samples. Primary 1 cutoff=6426.622, super-stitched peaks = 1650. Primary 2, cutoff = 6505.41. Super-stitched peaks=996. Recurrent-1 cutoff=5258.54. Super-stitched peaks=2177. Recurrent 2 cutoff=16346.6. Super-stitched peaks=777. **E.** Venn diagram of overlapping super-enhancer regions shared across patient primary samples and relapses. **F.** GO biological process association between SE regions identified in recurrent tumor sample 1, **G**. sample 2 -Log10(binomial p value) shown. **H.** Super Enhancer association with peaks and genes from both recurrent tumors. The gene and SE regions are preserved in resistant cell models.

Comparison of parental and resistant cells revealed remodeling of individual regulatory hubs rather than a widespread redistribution of hub connectivity. Among the most prominent changes was a 30% reduction in total contact signal within the OTX2 hub, encompassing 35 super-enhancers and 37 interaction anchors (Figure 4A). This reduction was accompanied by decreased OTX2 expression and increased expression of OTX2-AS1 and neighboring LncRNAs, suggesting altered regulation of the OTX2 locus during resistance. Reduced interaction strength was also observed at the chromosome 17 hub, which contains MSI2, SRSF1, and DYNLL2. Conversely, increased connectivity was detected at several discrete genomic regions, including a histone gene cluster associated with HMGN4 on chromosome 6, the JUN/FGGY region on chromosome 1 (58.73–59.74 Mb), and, most prominently, the RGS16-associated enhancer hub on chromosome 1 (182.57– 182.90 Mb) (Figure 4C). These loci contain genes implicated in metabolic regulation, chromatin structure, cellular proliferation and survival, Hippo/Yap signaling, and JNK/p38 MAPK signaling^21–23^. Their altered connectivity suggests that resistance-associated enhancer remodeling may extend beyond developmental programs to regulatory networks involved in cellular stress adaptation.

Importantly, increased regulatory connectivity was not uniformly associated with transcriptional activation. At the SOX4 locus, enhancer interactions increased despite reduced gene expression. Furthermore, the majority of hyperconnected hubs were dominated by EE interactions rather than direct EP contacts, consistent with the organization of these regions into interconnected regulatory communities. These findings link WEE1 inhibitor resistance to rewiring of highly connected enhancer hubs, in which established networks weaken, while connectivity increases at loci associated with developmental and adaptive signaling.

### Patient tumor comparisons recognize conserved chromatin architecture and resistance-associated enhancer remodeling

To assess the relevance of our models to patient tumors, we compared Hi-C profiles from primary Group 3 tumors with parental and resistant cells at four representative loci. Virtual 4C showed that both cell populations retained contact profiles resembling primary tumors (Supplementary Figure 4A,B). We then examined enhancer remodeling using previously generated single-cell ATAC-seq datasets from matched primary and recurrent Group 3 MB^16^. Recurrent tumors exhibited a redistribution of accessibility at regulatory regions, including several genomic loci altered in our AZD1775-resistant models (Figure 4D). Accessible regions were linked to neural progenitor maintenance, cerebellar precursor proliferation and differentiation, and p38/MAPK signaling (Figure 4E–G), consistent with adaptive programs in the resistant models. The most altered regions included loci on chromosomes 1 and 12; the chromosome 1 locus near 200 Mb also showed altered enhancer connectivity in resistant cells (Figure 4H). Together, these findings show that resistant cells retain a chromatin architecture resembling primary Group 3 tumors, while selected enhancer regions undergo changes also observed at recurrence. This convergence supports an association between enhancer remodeling and developmental plasticity in resistant cells.

### CDK7 inhibition overcomes WEE1 inhibitor resistance and suppresses the self-renewal capacity of resistant medulloblastoma cells

Chromatin analyses revealed remodeled enhancer interactions and regulatory hubs linked to developmental transcriptional programs in WEE1 inhibitor-resistant cells. To identify exploitable dependencies, we screened parental and AZD1775-resistant cells, identifying CDK7 as a leading candidate whose inhibition preferentially impaired resistant-cell growth (Figure 5A; Supplementary Figure 5A). Given CDK7’s role in Pol II transcriptional initiation and regulation, we tested whether its inhibition could mitigate WEE1 inhibitor resistance. AZD1775 and the CDK7 inhibitor THZ1 synergized across Group 3 MB models in Bliss and Loewe analyses (Figure 5B).

**Figure 5.**
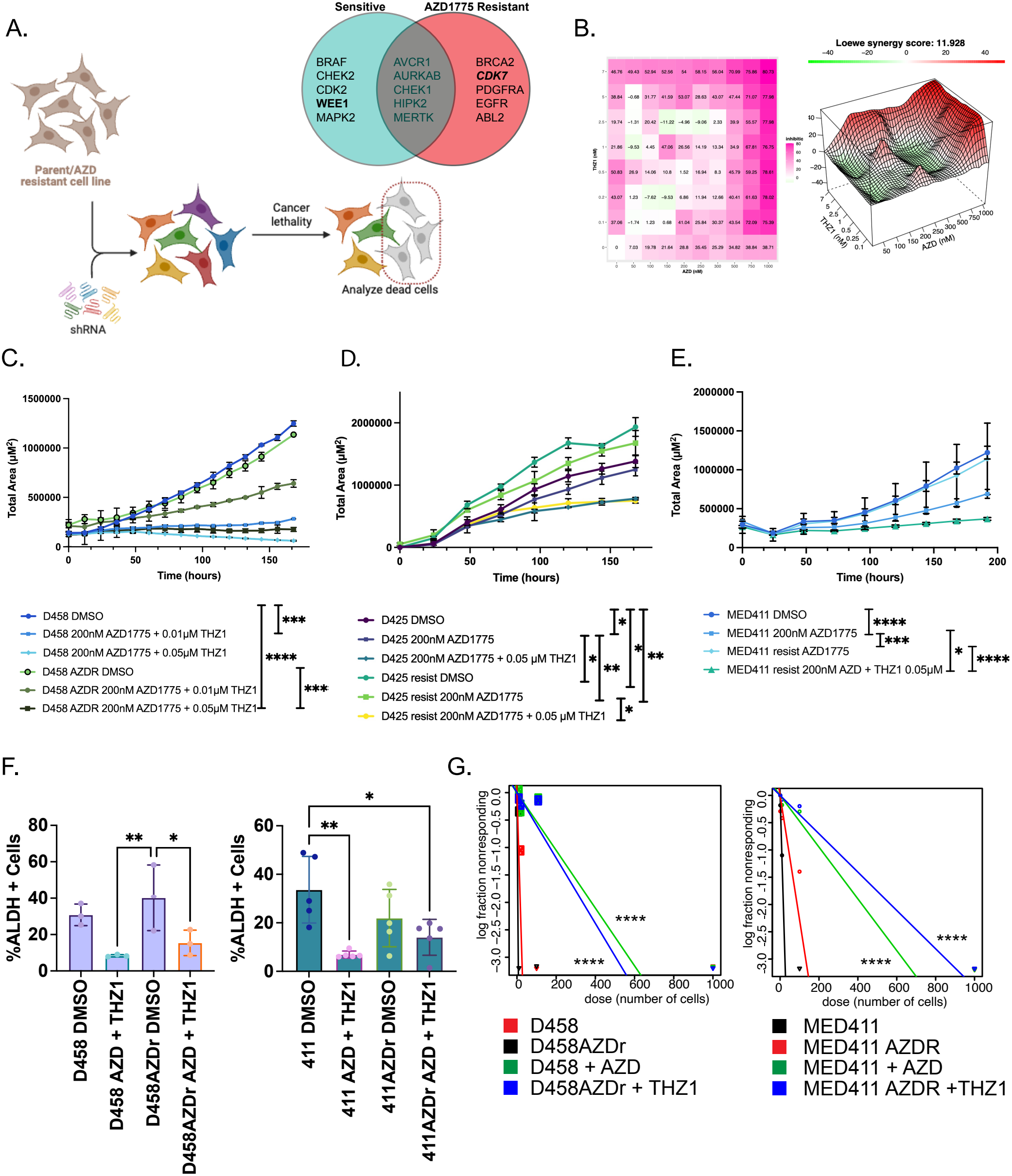
CDK7 inhibition synergizes with AZD1775 to block resistant cell growth. **A.** shRNA library screen consisting of 4185 shRNAs in D458 parent and AZD1775-resistant cells. Schematic and list of top affected kinases in resistant cells. **B.** Synergy between THZ1 and AZD1775 heat map with % inhibition reported (left), Topography graph, Loewe synergy score=11.928. **C.** Neurosphere growth assay over 200 hours. D458 exposed to DMSO, 200nM AZD1775 + 0.01μM THZ1, 200nM AZD1775 + 0.05μM THZ1, D458 AZDR + DMSO, D458 AZDR + 200nM AZD1775 + 0.01μM THZ1, D458 AZDR + 200nM AZD1775 + 0.05μM THZ1. Total Area (μM^2^) reported, D458 DMSO vs D458 200nM AZD1775 + 0.01μM THZ1, P=0.0, ***; D458 DMSO vs D458 AZDR + 200nM AZD1775 + 0.05μM THZ1, P=0.0, ****; D458 AZDR DMSO vs D458 AZDR + 200nM AZD1775 + 0.05μM THZ1, P=0.00, ***. Two-way ANOVA, Tukey’s multiple comparisons, N=3. **D.** Neurosphere growth assay over 200 hours. D425 exposed to DMSO, 200nM AZD1775, 200nM AZD1775 + 0.05μM THZ1, D425 AZDR + DMSO, D425 AZDR + 200nM AZD1775, D425 AZDR + 200nM AZD1775 + 0.05μM THZ1. Total Area (μM^2^) reported, D425 DMSO vs D425 200nM AZD1775, P=0.046, *; D425 DMSO vs D425 AZDR, P=0.0175, *; D425 DMSO vs D425 AZDR + 200nM AZD1775, P=0.0023, **; D425200nM AZD1775 vs D425 AZDR, P=0.02, *; D425 200nM AZD1775 vs D425 AZDR + 200nM AZD1775, P=0.0042, **; D425 AZDR + 200nM AZD1775 vs D425 AZDR + 200nM AZD + 0.05μM THZ1, P=0.047, *. Two-way ANOVA, Tukey’s multiple comparisons, N=3. **E.** Neurosphere growth assay over 200 hours. MED411 exposed to DMSO, 200nM AZD1775, MED411 AZDR DMSO, and MED411 AZDR + 200nM AZD1775 + 0.05μM THZ1. Total Area (μM^2^) reported, MED411 DMSO vs MED411 200nM AZD, P<0.0001, ****; MED411 200nM AZD vs MED411 AZDR, P=0.0002; MED411 AZDR vs MED411 AZDR + 200nM AZD + 0.05μM THZ1, P<0.0001,****; MED411 + 200nM AZD vs MED411 AZDR + 200nM AZD + THZ1, P=0.014,*. Two-way Anova, Tukey’s multiple comparisons, N=3 **F.** %ALDH+ D458, D458AZDR, MED411, and MED411AZDR, treated with 200nM AZD +5nM THZ1 or DMSO. One-way ANOVA, multiple comparisons, N=3. **,p<0.006; *, P<0.0153 **G.** Extreme limiting dilution assay of D458 vs D458 AZDR, D458 vs D458 AZDR + AZD, D458 vs D458 AZDR + AZD+THZ1. (Pr(>ChiSq) P= 0.00626,**; P=2.69e^−10^,****; P=7.81e^−10^,****), N=3. (right) Extreme limiting dilution assay of MED411 vs MED411 AZDR, MED411 vs MED411 AZDR + AZD, MED411 vs MED411 AZDR +AZD +THZ1. Chi-square test, P=0.00275,***; P=1.41e^−10^, ****; P=4.68e-^12^, ****), N=3.

We next examined the effects of combined WEE1 and CDK7 inhibition on neurosphere growth in parental and resistant D458, D425, and MED411 cells. While AZD1775-resistant cells maintained neurosphere growth in the presence of 200 nM AZD1775, the addition of THZ1 at 5–10nM markedly suppressed growth across all three resistant models (Figure 5C–E; Supplementary Figure 5B–E). Given the enrichment of progenitor-associated transcriptional programs in resistant cells, we examined whether acquisition of resistance was accompanied by an increase in cells exhibiting stem-like characteristics. Flow cytometric analysis of aldehyde dehydrogenase (ALDH) activity revealed a higher proportion of ALDH-positive cells in resistant populations than in their parental counterparts. Importantly, THZ1 treatment reduced this population, suggesting that CDK7 inhibition preferentially compromises a cellular compartment associated with the resistant state (Figure 5F).

To determine whether this effect extended to self-renewal capacity of resistant cells, we performed extreme limiting dilution assays. CDK7 inhibition substantially reduced the frequency of sphere-initiating cells in AZD1775-resistant populations, indicating impairment of the cells’ capacity to regenerate tumor spheres (Figure 5G). We next assessed if the loss of viability and self-renewal was accompanied by restoration of apoptotic signaling. Annexin V flow cytometry demonstrated increased apoptosis following THZ1 treatment, including in cells that had acquired resistance to AZD1775 (Supplementary Figure 5F,G). Western analysis further revealed increased PARP cleavage following CDK7 inhibition, an effect that was particularly prominent in resistant cells (Supplementary Figure 5H,I). These findings indicate that CDK7 inhibition restores susceptibility to apoptotic cell death in populations that tolerate sustained WEE1 inhibition. These findings suggest that the resistant cellular state remains dependent on transcriptional regulatory mechanisms that can be therapeutically disrupted.

### CDK7 inhibition suppresses enhancer-associated RNA polymerase II occupancy and reverses resistance-associated transcriptional programs

Based on the sensitivity of WEE1 inhibitor-resistant cells to CDK7 inhibition, we asked if this vulnerability reflects dependence on enhancer-associated transcriptional programs identified in our chromatin analyses. To test whether CDK7 inhibition disrupts enhancer and SE-linked transcription, we profiled H3K27ac and RNA Pol II occupancy by ChIP in parental cells, resistant AZDR cells, and resistant AZDR cells treated with 10 nm THZ1.

Genome-wide analysis reveals a 24% reduction in total RNA Pol II following THZ1 treatment (Figure 6A). Regions 2kb distal of the transcriptional start site (TSS) show a prevalent decrease in Pol II occupancy at distal regulatory elements, including enhancers and super-enhancers (Supplementary Figure 6A-C). In contrast, regions with the strongest promoter-proximal Pol II enrichment were relatively retained, indicating CDK7 inhibition differentially affected Pol II occupancy (Supplementary Figure 6C). H3K27ac profiling similarly reveals depletion at the TSS following treatment, and an unchanged binomial distribution, suggesting minimal redistribution of H3K27ac in resistant cells (Figure 6B, Supplementary Figure 6D). Comparing the regions of RNA Pol II and H3K27ac co-occupancy reveals that resistant cells maintain a higher percentage of RNA Pol II association at typical enhancer regions, whereas co-occupancy of RNA Pol II with SE-associated regions was comparable between conditions (Figure 6C).

**Figure 6.**
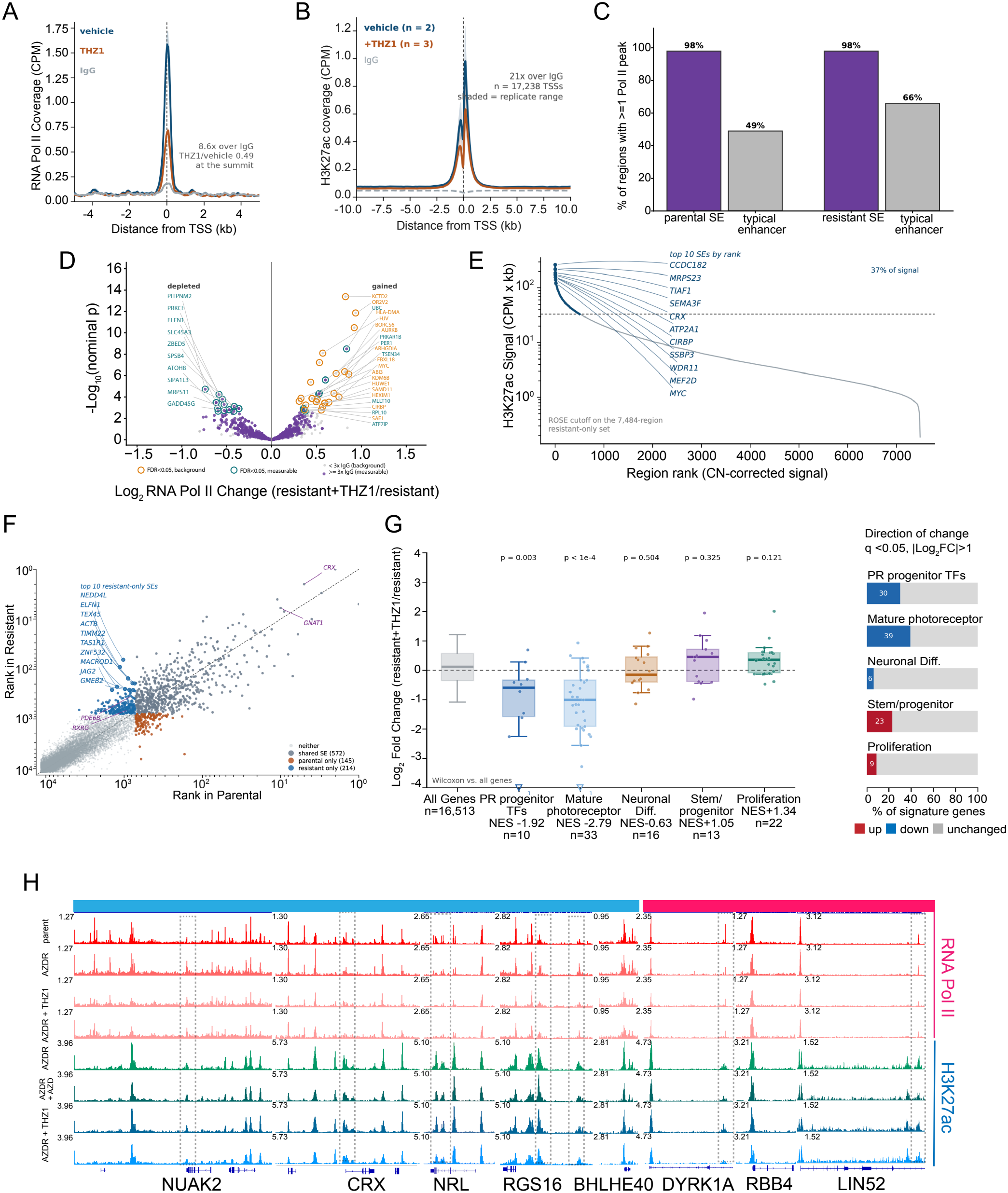
CDK7 combination facilitates collapse of resistant gene expression. **A.** RNA Pol II TSS in D458 parent and D458 AZDR + 5nM THZ1. **B.** H3K27ac peak profile at TSS in D458 AZDR and D458 AZDR + 5nM THZ1. **C.** H3K27ac and RNA Pol II peak overlap at super enhancers and typical enhancers. **D.** Log2 Pol II peak change in THZ1-treated resistant cells vs AZDR D458 cells (x-axis). -Log10 P-value SE Rank (y-axis). Turquoise label: measurable FDR<0.05. Orange label: FDR < 0.05 at background. **E.** Super Enhancer rank list in AZDR-resistant cells, copy-number corrected. **F.** Comparison of ranked SE in D458 AZDR cells compared to parental. Highlighted parent-only SE (orange), resistant-only SE (blue). Photoreceptor SE loci present in both conditions, highlighted in purple. **G.** Gene expression signatures against D458 AZDR + THZ1. **H.** Discordant RNA Pol II profile in downregulated genes (blue) and upregulated (pink) DREAM complex genes. H3K27ac peaks in green-blue. Grey boxes indicate enhancer regions.

Next, the effects of CDK7 inhibition on individual SE-associated regions were examined. Treatment with THZ1 reduced RNA Pol II occupancy at ATOH8, GADD45G, ZBED5, PRKCE, ELFN1, and PIPTNM2, genes involved in transcriptional regulation, developmental signaling cascades, and cell survival (Figure 6D). Conversely, increased Pol II occupancy was detected near regulatory regions associated with MLLT10, PER1, ATF7IP, and UBC, genes that regulate the stress response, epigenetic remodeling, and maintenance of heterochromatin (Figure 6D).

To examine the enhancer landscape associated with resistance, the distribution and relative activity of super-enhancers in parental versus resistant cells were assessed. In resistant cells, the top-ranking SEs accounted for 37% of the H3K27ac peak-signal, reflecting the disproportionate activity of the select regulatory regions (Figure 6E). Locus-specific enhancer communities near NEDD4L, ELFN2, and JAG2 exhibited greater H3K27ac enrichment. However, the corresponding regions in parental cells showed minimal H3K27ac enrichment (Figure 6F). These findings indicate that acquisition of resistance is accompanied by increased regulatory activity at select enhancer clusters, consistent with the redistribution of enhancer connectivity identified by H3K27ac HiChIP. The preferential reduction in distal Pol II occupancy following THZ1 treatment suggests that these resistance-associated regulatory regions may be particularly sensitive to disruption of CDK7-dependent transcription.

Transcriptomic analysis was integrated with these chromatin changes to evaluate the effects of CDK7 disruption on H3K27ac and RNA Pol II occupancy on a resistance-associated gene expression program (Supplementary Figure 6E,F). RNA sequencing following THZ1 treatment demonstrated substantial transcriptional reprogramming in AZD1775-resistant cells. Of the upregulated genes found in MED411 AZDR and D458 AZDR cells, 692 genes were downregulated by THZ1 treatment (Supplementary Figure 6E,F). GSEA demonstrated that THZ1 treatment attenuated transcriptional programs enriched at resistance (Figure 6G, Supplementary Figure 6G). Specifically, the progenitor_photoreceptor signature, which was consistently enriched in resistant cells and recurrent patient tumors^19^, is suppressed with CDK7i. In contrast, genes mediating proliferation, including components of the DREAM complex (FOXM1, RBBP4, and LIN52), increase expression (Figure 6G, Supplementary Figure 6G).

Incorporation of RNA Pol II and H3K27ac peak gene profiles further supports this transition. At BHLHE40, CRX, RGS16, and NRL loci, THZ1 treatment reduced RNA Pol II occupancy at enhancer-associated regions, further confirming disruption in the enhancer community at genes affiliated with the progenitor_photoreceptor resistance program (Figure 6H). However, regulatory regions associated with DREAM complex members retain RNA Pol II at promoters and enhancers (Figure 6H). Reduced Pol II occupancy was particularly evident at SE-associated regions surrounding CRX and NRL, consistent with their decreased transcriptional activity. Conversely, increased Pol II occupancy at the UBC and MLLT10 loci was associated with expression changes consistent with activation of alternative stress-response and transcriptional regulatory programs.

CDK7 inhibition reduces enhancer-associated Pol II occupancy, particularly at distal regulatory elements linked to developmental and resistance genes. Together with reduced self-renewal and restored apoptotic sensitivity, these results suggest CDK7-dependent transcription is a vulnerability of the adaptive resistant state.

## Discussion

Resistance limits the therapeutic potential of targeting MYC-driven replication stress in Group 3 medulloblastoma. Building on our rationale for WEE1 inhibition^13^, we found that acquired AZD1775 resistance is associated with developmental transcriptional reprogramming and enhancer-interaction remodeling within a largely conserved chromatin architecture. Importantly, resistant cells retain a vulnerability to CDK7 inhibition. These findings support a model in which resistance involves reorganization of developmental regulatory programs while preserving dependence on the transcriptional machinery required to maintain the resistant state.

This study deepens our prior analysis linking recurrent medulloblastoma cell states to metabolic and epigenetic remodeling^16^. Here, distinct therapeutic pressure extends our observations to include enhancer connectivity and transcriptional vulnerability as additional features of resistance. Together, the studies associate developmental plasticity in therapy adaptation. Prior work defined enhancer subgroup-specific regulatory circuitry, including an important role for OTX2 at distal regulatory elements in Group 3 disease^15,24^. In our models, the coexistence of resistance with photoreceptor-related transcriptional changes is compatible with the repurposing of developmental circuitry for tumor maintenance. However, signature enrichment does not establish that its genes drive resistance, and heterogeneous responses argue against a single endpoint for all resistant cells.

A central finding is that resistance-associated transcriptional reprogramming occurs without extensive disruption of higher-order chromatin organization. CTCF HiChIP demonstrated preservation of TAD boundaries alongside selective changes in loop strength and local insulation. H3K27ac HiChIP identified altered EP and EE interactions associated with resistance programs. Existing chromatin architecture may accommodate adaptation through focal remodeling of interactions. This distinction between chromatin contacts and transcriptional output is consistent with evidence that CTCF-contact disruption can have modest transcriptional effects^25^. Our data support this distinction, indicating that changes in specific regulatory interactions, rather than global architectural reorganization, accompany the altered transcriptional output of resistant cells. However, direct perturbation of individual enhancer interactions will be necessary to establish their functional contribution in resistant medulloblastoma.

The distinction between three-dimensional connectivity and conventional super-enhancer annotation is equally important. MYC amplification introduces an additional layer of complexity. Recent work identified a conserved enhancer supporting MYC expression within extrachromosomal DNA in Group 3 medulloblastoma^14^. The computational exclusion of the MYC amplicon from our analyses enabled examination of other regulatory communities. Our data do not imply biological suppression of MYC or eliminate amplification-associated regulation as a contributor to resistance. Integrating structural variation and copy number with regulatory measurements will be necessary to resolve these relationships.

The functional studies identify transcriptional inhibition as a strategy for targeting the resistant phenotype. CDK7 regulates RNA Pol II initiation, and THZ1 provides a means of perturbing this activity^26^. Transcriptional repression can constrain adaptive responses to targeted therapy^27^. We have previously demonstrated that CDK7 regulates transcription of homologous-repair networks and is a vulnerability in Group 3 medulloblastoma^28^. CDK7 inhibition has also been reported to suppress Hedgehog pathway output and overcome resistance to Smoothened antagonists in SHH MB models^29^. We extend this rationale to acquired WEE1-inhibitor resistance in Group 3 medulloblastoma and connect the therapeutic response with developmental expression programs and enhancer-associated transcription. This context is distinct from SHH pathway blockade, and the efficacy of the combination need not depend on the same downstream effectors. The preferential suppression of developmental resistance-associated transcription, together with reduced self-renewal and increased apoptosis, supports a dependence of the resistant phenotype on CDK7-associated transcriptional regulation. Whether this reflects direct CDK7 activity at individual enhancer communities or a broader requirement for transcriptional initiation remains to be established.

These findings provide a justification for combining checkpoint inhibition with strategies targeting transcriptional adaptation. However, THZ1 is an established CDK7-directed inhibitor but exhibits broader CDK activity under certain experimental conditions^30^. Studies using selective CDK7 inhibitors and orthogonal genetic approaches will therefore be important to establish target-specific effects. Recent work with the selective inhibitor Q901 has demonstrated suppression of MYC- and E2F-associated transcriptional programs and DNA repair pathways, providing additional support for this therapeutic strategy^31^. Furthermore, although THZ1 reduced enhancer-associated Pol II occupancy, our experiments do not establish that CDK7 inhibition directly disrupts physical EE contacts. Validation in orthotopic resistant models, including CNS exposure, tolerability, and the relative efficacy of concurrent versus sequential treatment, will be necessary to determine the translational potential of this approach.

Together, our findings link WEE1-inhibitor resistance to developmental transcriptional and enhancer remodeling and identify a druggable vulnerability. Resistant cells may retain dependence on transcriptional regulation despite changes in developmental state. Defining the regulatory elements and kinases that sustain this dependence could guide combinations targeting both the initial tumor vulnerability and treatment-emergent adaptation, while accounting for variation among tumors and therapeutic pressures.

## Acknowledgements

We would like to thank Dr. Darell D. Bigner (Duke University) for generously providing the D458 cell line used in this study. The University of Colorado Cancer Center Genomics and Microarray Shared Resource for their assistance with RNA-Sequencing and ChIP-Sequencing. Daniel Moreira for original creation of AZDR D458 cells. During the preparation of this work the authors used Claude Science in order to run R and Python scripts for the purposes of calling loops, boundaries, generating virtual 4C plots, and creating visualizations. After using this tool, we reviewed and edited the content as needed and take full responsibility for the content of the published article, including analysis of statistical data using AI tools. The full list of software is included in the supplementary methods.

## Author contributions

RV and BV designed the study. BV, RV, and KS wrote the manuscript. BV conducted HiChIP, molecular assays, data analysis, and prepared figures. KS performed Cut and Run, ChIP, and molecular assays. DW performed RNA-seq analysis and GSEA. TL, JGC, and TP performed ROSE analysis on scATAC patient samples. PB and ND provided MB HiC data.

## Ethics Statement

Our research complies with all ethical regulations. No animals were used in this study. Human MB samples were collected and viably banked at the time of surgery at Children’s Colorado with informed written consent from the parents or legally authorized individuals (COM-IRB 95-500) over a 10-year period.

## Data Availability

All data are available in the Gene Expression Omnibus (GEO) database: HiC accession number GSE267473; scATAC GEO super series GSE283621.

## Lay Summary

Group 3 medulloblastoma is a highly aggressive childhood brain cancer that can recur after treatment. In this study, we investigated how cancer cells adapt to AZD1775, a drug to which cancers often develop resistance. AZD1775 inhibits the protein WEE1, a cell-cycle checkpoint gatekeeper that allows tumor cells to continue growing.

AZD1775-resistant medulloblastoma cells switched on gene programs linked to early brain development and photoreceptor cell identity. Similar programs have been observed in recurrent medulloblastoma. We examined the cells’ DNA organization and found that select connections between gene control regions changed, while the overall organization remained stable. These shifts in gene control connections could enable cancer cells to develop resistant-gene programs.

We then identified a weakness in the resistant cells. These resistant cells relied on CDK7, a protein involved in turning genes on. Blocking CDK7 with THZ1, together with AZD1775, reduced cancer-cell growth and increased cell death. The treatment also weakened the activity of gene programs associated with resistance.

These findings suggest that targeting how resistant tumor cells regulate gene activity could help address treatment resistance. The results are from cell models, so further research is necessary before this approach can be considered a treatment for patients.

