## Supplementary figures and images for "Enhancer network remodeling sustains developmental transcriptional programs and reveals a CDK7 vulnerability in therapy resistant medulloblastoma"

### Supplementary Figure 1

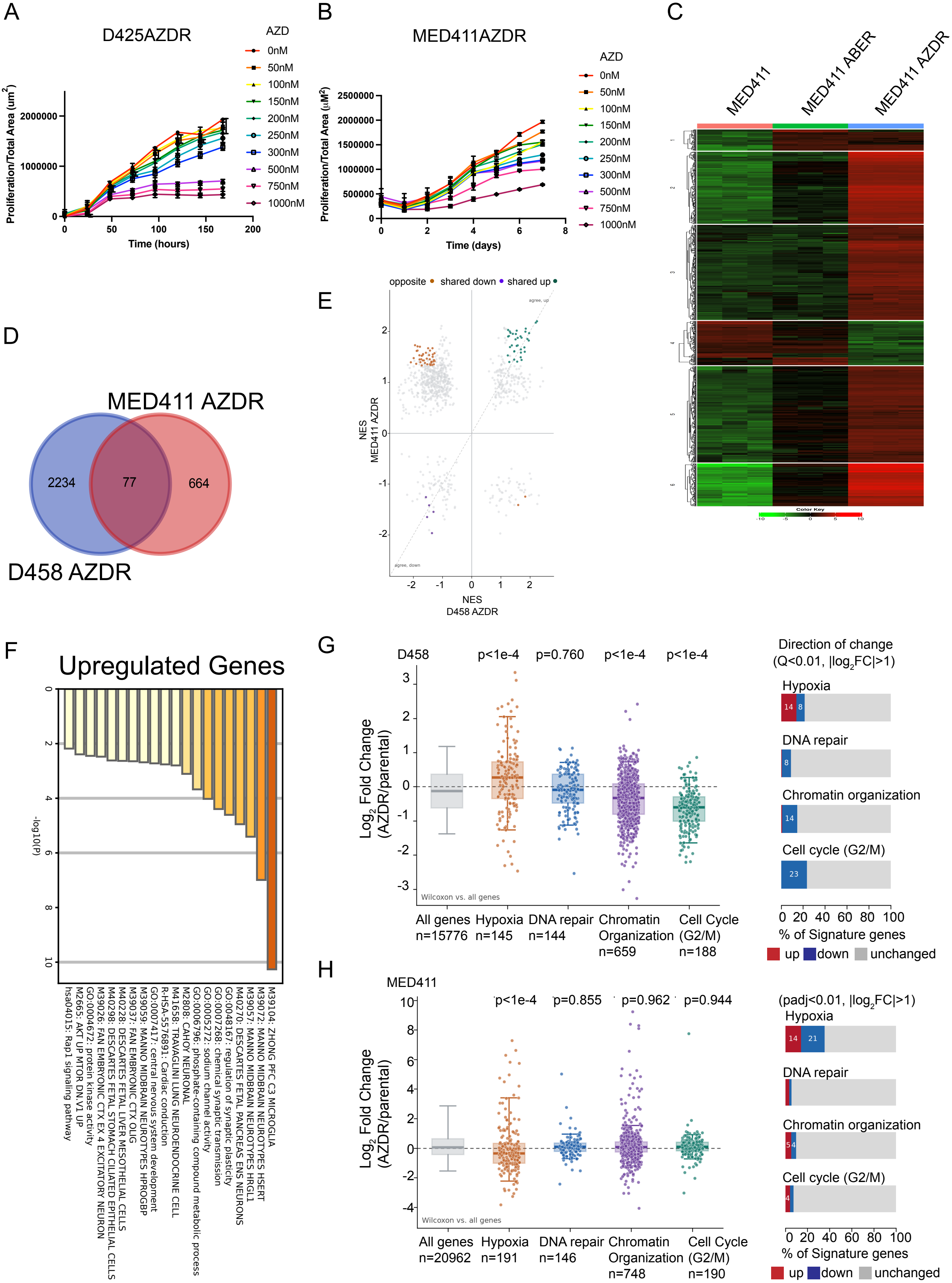

A
D425AZDR
Proliferation/Total Area ($um^2$)
0 1000000 2000000
0 50 100 150 200
Time (hours)
AZD
0nM
50nM
100nM
150nM
200nM
250nM
300nM
500nM
750nM
1000nM
B
MED411AZDR
Proliferation/Total Area ($\mu M^2$)
0 500000 1000000 1500000 2000000 2500000
0 2 4 6 8
Time (days)
AZD
0nM
50nM
100nM
150nM
200nM
250nM
300nM
500nM
750nM
1000nM
C
MED411
MED411 ABER
MED411 AZDR
1
2
3
4
5
6
Color Key
-10 -5 0 5 10
D
MED411 AZDR
2234
77
664
D458 AZDR
E
opposite
shared down
shared up
agree, up
agree, down
NES
MED411 AZDR
2 1 0 -1 -2
-2 -1 0 1 2
NES
D458 AZDR
F
Upregulated Genes
-log10(P)
0 2 4 6 8 10
M39104: ZHONG PFC C3 MICROGLIA
M39072: MANNO MIDBRAIN NEUROTYPES HSERT
M39057: MANNO MIDBRAIN NEUROTYPES HRGL1
M40270: DESCARTES FETAL PANCREAS ENS NEURONS
GO:0048167: regulation of synaptic plasticity
GO:0007268: chemical synaptic transmission
GO:0005272: sodium channel activity
GO:0006796: phosphate-containing compound metabolic process
M2808: CAHOY NEURONAL
M41658: TRAVAGLINI LUNG NEUROENDOCRINE CELL
R-HSA-5576891: Cardiac conduction
GO:0007417: central nervous system development
M39059: MANNO MIDBRAIN NEUROTYPES HPROGBP
M39037: FAN EMBRYONIC CTX OLIG
M40228: DESCARTES FETAL LIVER MESOTHELIAL CELLS
M40298: DESCARTES FETAL STOMACH CILIATED EPITHELIAL CELLS
M39026: FAN EMBRYONIC CTX EX 4 EXCITATORY NEURON
GO:0004672: protein kinase activity
M2665: AKT UP MTOR DN.V1 UP
hsa04015: Rap1 signaling pathway
G
D458
p<1e-4
p=0.760
p<1e-4
p<1e-4
$Log_2$ Fold Change
(AZDR/parental)
3 2 1 0 -1 -2 -3
Wilcoxon vs. all genes
All genes n=15776
Hypoxia n=145
DNA repair n=144
Chromatin Organization n=659
Cell Cycle (G2/M) n=188
Direction of change
(Q<0.01, $|log_2FC|>1$)
Hypoxia
14 8
DNA repair
8
Chromatin organization
14
Cell cycle (G2/M)
23
0 20 40 60 80 100
% of Signature genes
up
down
unchanged
H
MED411
p<1e-4
p=0.855
p=0.962
p=0.944
$Log_2$ Fold Change
(AZDR/parental)
10 8 6 4 2 0 -2 -4
Wilcoxon vs. all genes
All genes n=20962
Hypoxia n=191
DNA repair n=146
Chromatin Organization n=748
Cell Cycle (G2/M) n=190
(padj<0.01, $|log_2FC|>1$)
Hypoxia
14 21
DNA repair
Chromatin organization
5 4
Cell cycle (G2/M)
4
0 20 40 60 80 100
% of Signature genes
up
down
unchanged

### Supplementary Figure 2

A

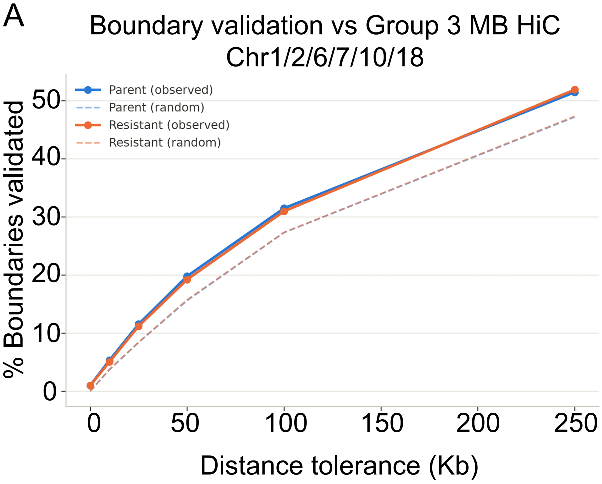

Boundary validation vs Group 3 MB HiC
Chr1/2/6/7/10/18
% Boundaries validated
50
40
30
20
10
0
Parent (observed)
Parent (random)
Resistant (observed)
Resistant (random)
0
50
100
150
200
250
Distance tolerance (Kb)


B

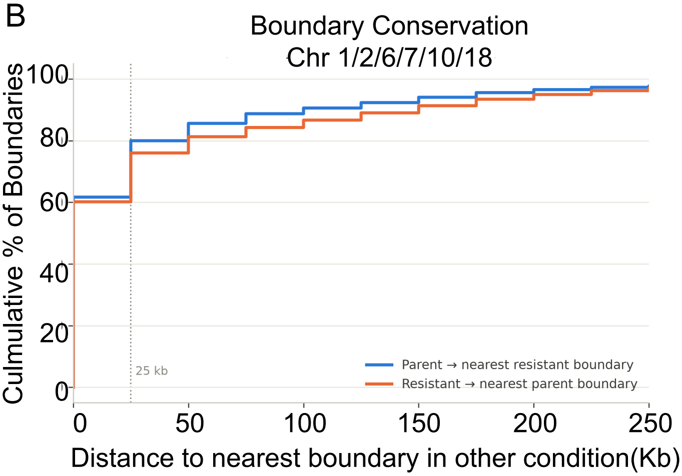

Boundary Conservation
Chr 1/2/6/7/10/18
Culmulative % of Boundaries
100
80
60
40
20
0
25 kb
Parent → nearest resistant boundary
Resistant → nearest parent boundary
0
50
100
150
200
250
Distance to nearest boundary in other condition(Kb)


C

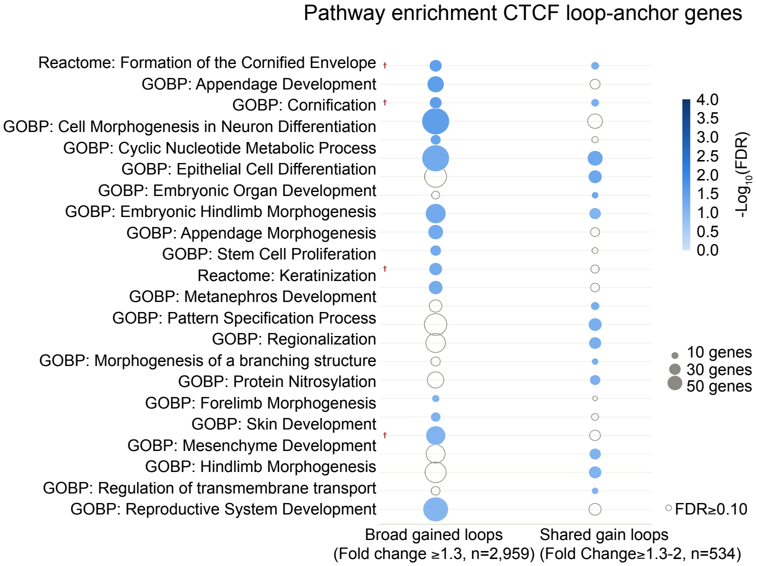

Pathway enrichment CTCF loop-anchor genes
Reactome: Formation of the Cornified Envelope †
GOBP: Appendage Development
GOBP: Cornification †
GOBP: Cell Morphogenesis in Neuron Differentiation
GOBP: Cyclic Nucleotide Metabolic Process
GOBP: Epithelial Cell Differentiation
GOBP: Embryonic Organ Development
GOBP: Embryonic Hindlimb Morphogenesis
GOBP: Appendage Morphogenesis
GOBP: Stem Cell Proliferation
Reactome: Keratinization †
GOBP: Metanephros Development
GOBP: Pattern Specification Process
GOBP: Regionalization
GOBP: Morphogenesis of a branching structure
GOBP: Protein Nitrosylation
GOBP: Forelimb Morphogenesis
GOBP: Skin Development †
GOBP: Mesenchyme Development
GOBP: Hindlimb Morphogenesis
GOBP: Regulation of transmembrane transport
GOBP: Reproductive System Development
Broad gained loops
(Fold change ≥1.3, n=2,959)
Shared gain loops
(Fold Change≥1.3-2, n=534)
4.0
3.5
3.0
2.5
2.0
1.5
1.0
0.5
0.0
$-Log_{10}(FDR)$
10 genes
30 genes
50 genes
FDR≥0.10

### Supplementary Figure 3

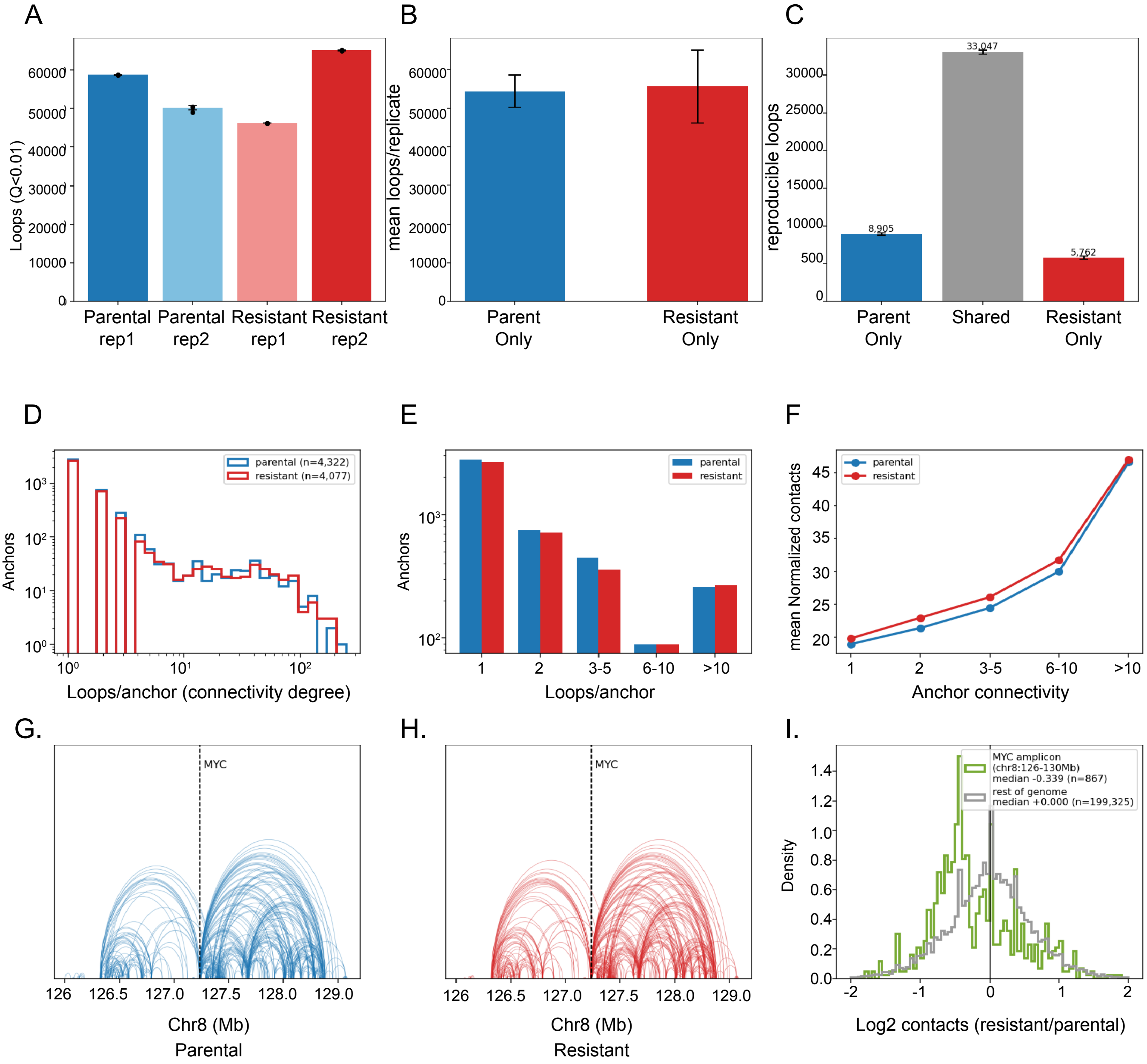


A
Loops (Q<0.01)
60000
50000
40000
30000
20000
10000
0
Parental rep1
Parental rep2
Resistant rep1
Resistant rep2

B
mean loops/replicate
60000
50000
40000
30000
20000
10000
0
Parent Only
Resistant Only

C
reproducible loops
30000
25000
20000
15000
10000
500
0
8,905
33,047
5,762
Parent Only
Shared
Resistant Only

D
Anchors
$10^3$
$10^2$
$10^1$
$10^0$
parental (n=4,322)
resistant (n=4,077)
$10^0$
$10^1$
$10^2$
Loops/anchor (connectivity degree)

E
Anchors
$10^3$
$10^2$
parental
resistant
1
2
3-5
6-10
>10
Loops/anchor

F
mean Normalized contacts
45
40
35
30
25
20
parental
resistant
1
2
3-5
6-10
>10
Anchor connectivity

G.
MYC
126
126.5
127.0
127.5
128.0
129.0
Chr8 (Mb)
Parental

H.
MYC
126
126.5
127.0
127.5
128.0
129.0
Chr8 (Mb)
Resistant

I.
Density
1.4
1.2
1.0
0.8
0.6
0.4
0.2
0.0
MYC amplicon (chr8:126-130Mb) median -0.339 (n=867)
rest of genome median +0.000 (n=199,325)
-2
-1
0
1
2
Log2 contacts (resistant/parental)

### Supplementary Figure 4

A

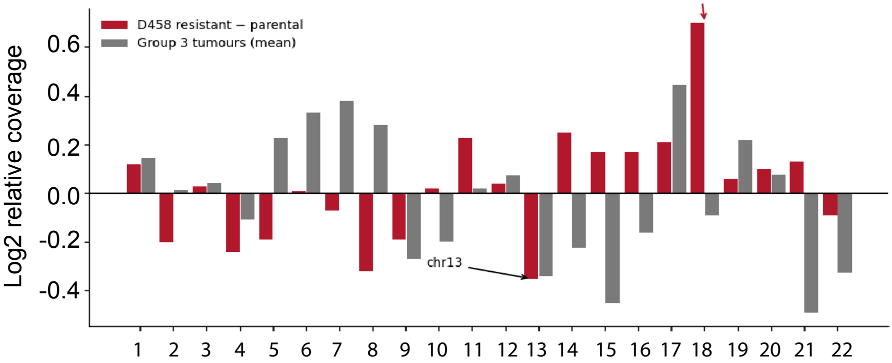


B

Association with Group 3 primary tumor contact level Virtual 4C

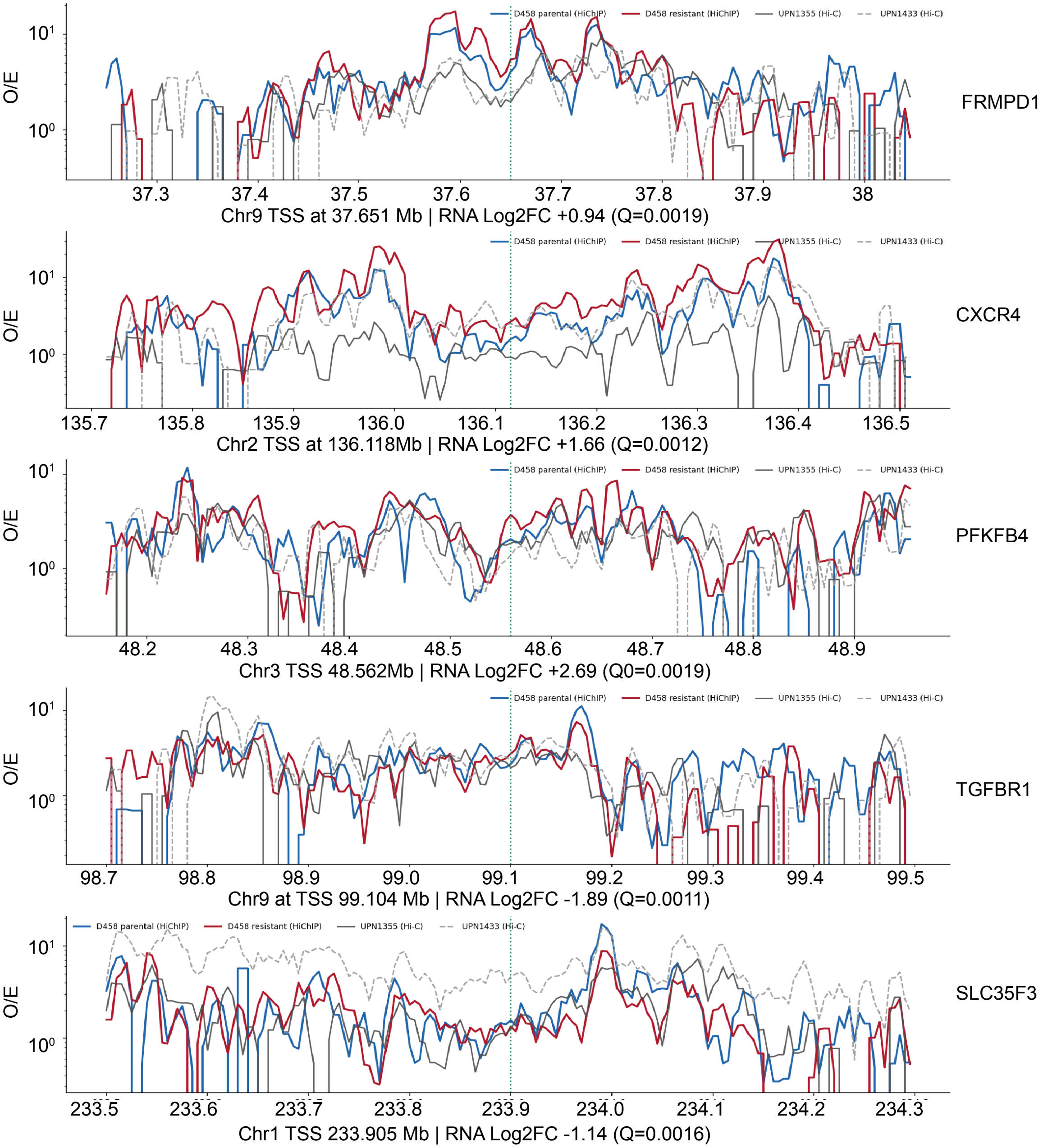

### Supplementary Figure 5

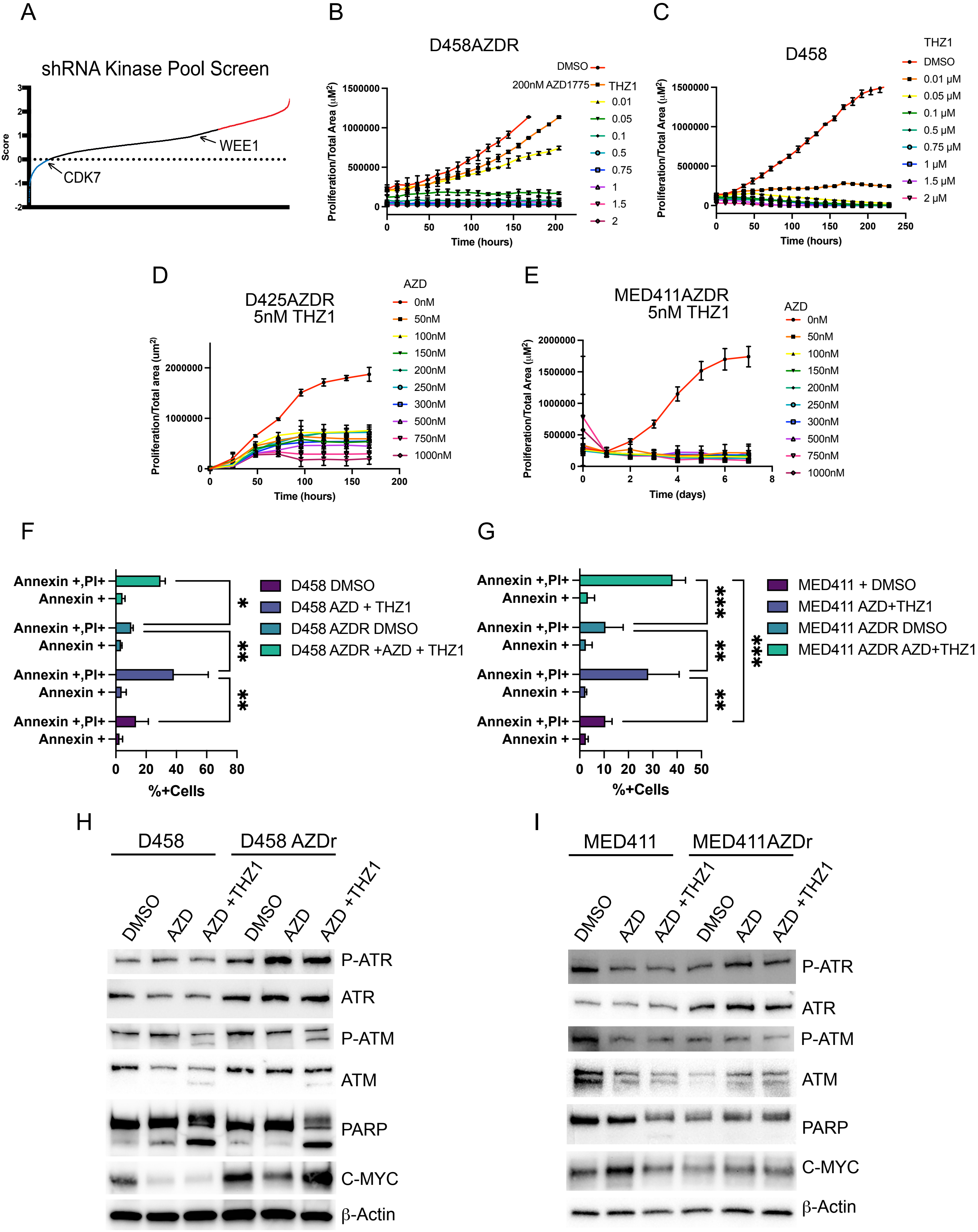

A
shRNA Kinase Pool Screen
Score
3
2
1
0
-1
-2
WEE1
CDK7

B
D458AZDR
Proliferation/Total Area ($\mu M^2$)
1500000
1000000
500000
0
0 50 100 150 200
Time (hours)
DMSO
200nM AZD1775
THZ1
0.01
0.05
0.1
0.5
0.75
1
1.5
2

C
D458
Proliferation/Total Area ($\mu M^2$)
1500000
1000000
500000
0
0 50 100 150 200 250
Time (hours)
THZ1
DMSO
0.01 µM
0.05 µM
0.1 µM
0.5 µM
0.75 µM
1 µM
1.5 µM
2 µM

D
D425AZDR
5nM THZ1
Proliferation/Total area ($um^2$)
2000000
1000000
0
0 50 100 150 200
Time (hours)
AZD
0nM
50nM
100nM
150nM
200nM
250nM
300nM
500nM
750nM
1000nM

E
MED411AZDR
5nM THZ1
Proliferation/Total Area ($\mu M^2$)
2000000
1500000
1000000
500000
0
0 2 4 6 8
Time (days)
AZD
0nM
50nM
100nM
150nM
200nM
250nM
300nM
500nM
750nM
1000nM

F
Annexin +,PI+
Annexin +
Annexin +,PI+
Annexin +
Annexin +,PI+
Annexin +
Annexin +,PI+
Annexin +
0 20 40 60 80
%+Cells
*
**
**
D458 DMSO
D458 AZD + THZ1
D458 AZDR DMSO
D458 AZDR +AZD + THZ1

G
Annexin +,PI+
Annexin +
Annexin +,PI+
Annexin +
Annexin +,PI+
Annexin +
Annexin +,PI+
Annexin +
0 10 20 30 40 50
%+Cells
***
**
**
***
MED411 + DMSO
MED411 AZD+THZ1
MED411 AZDR DMSO
MED411 AZDR AZD+THZ1

H
D458
D458 AZDr
DMSO
AZD
AZD +THZ1
DMSO
AZD
AZD +THZ1
P-ATR
ATR
P-ATM
ATM
PARP
C-MYC
β-Actin

I
MED411
MED411AZDr
DMSO
AZD
AZD +THZ1
DMSO
AZD
AZD +THZ1
P-ATR
ATR
P-ATM
ATM
PARP
C-MYC
β-Actin

### Supplementary Figure 6

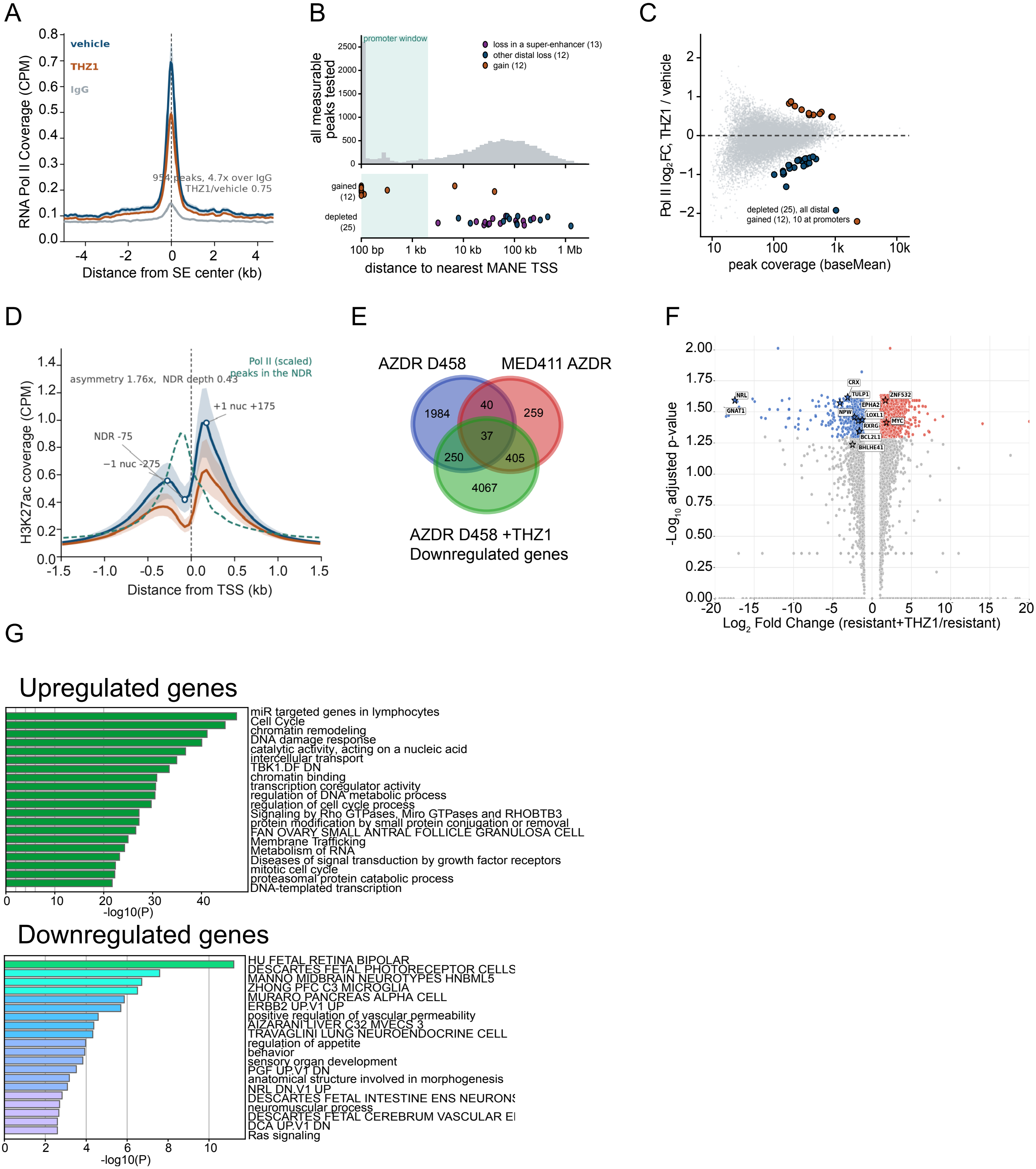

A
RNA Pol II Coverage (CPM)
0.8
0.7
0.6
0.5
0.4
0.3
0.2
0.1
0.0
vehicle
THZ1
IgG
954 peaks, 4.7x over IgG
THZ1/vehicle 0.75
-4
-2
0
2
4
Distance from SE center (kb)
B
all measurable peaks tested
2500
2000
1500
1000
500
0
promoter window
loss in a super-enhancer (13)
other distal loss (12)
gain (12)
gained (12)
depleted (25)
100 bp
1 kb
10 kb
100 kb
1 Mb
distance to nearest MANE TSS
C
Pol II $\log_2$FC, THZ1 / vehicle
2
1
0
−1
−2
depleted (25), all distal
gained (12), 10 at promoters
10
100
1k
10k
peak coverage (baseMean)
D
H3K27ac coverage (CPM)
1.4
1.2
1.0
0.8
0.6
0.4
0.2
0.0
Pol II (scaled)
peaks in the NDR
asymmetry 1.76x, NDR depth 0.43
+1 nuc +175
NDR -75
−1 nuc -275
-1.5
-1.0
-0.5
0.0
0.5
1.0
1.5
Distance from TSS (kb)
E
AZDR D458
MED411 AZDR
1984
40
259
37
250
405
4067
AZDR D458 +THZ1
Downregulated genes
F
$-Log_{10}$ adjusted p-value
2.00
1.75
1.50
1.25
1.00
0.75
0.50
0.25
0.00
NRL
GNAT1
CRX
TULP1
EPHA2
NPW
LOXL1
RXRG
BCL2L1
BHLHE41
ZNF532
MYC
-20
-15
-10
-5
0
5
10
15
20
$Log_2$ Fold Change (resistant+THZ1/resistant)
G
Upregulated genes
miR targeted genes in lymphocytes
Cell Cycle
chromatin remodeling
DNA damage response
catalytic activity, acting on a nucleic acid
intercellular transport
TBK1.DF DN
chromatin binding
transcription coregulator activity
regulation of DNA metabolic process
regulation of cell cycle process
Signaling by Rho GTPases, Miro GTPases and RHOBTB3
protein modification by small protein conjugation or removal
FAN OVARY SMALL ANTRAL FOLLICLE GRANULOSA CELL
Membrane Trafficking
Metabolism of RNA
Diseases of signal transduction by growth factor receptors
mitotic cell cycle
proteasomal protein catabolic process
DNA-templated transcription
0
10
20
30
40
-log10(P)
Downregulated genes
HU FETAL RETINA BIPOLAR
DESCARTES FETAL PHOTORECEPTOR CELLS
MANNO MIDBRAIN NEUROTYPES HNBML5
ZHONG PFC C3 MICROGLIA
MURARO PANCREAS ALPHA CELL
ERBB2 UP.V1 UP
positive regulation of vascular permeability
AIZARANI LIVER C32 MVECS 3
TRAVAGLINI LUNG NEUROENDOCRINE CELL
regulation of appetite
behavior
sensory organ development
PGF UP.V1 DN
anatomical structure involved in morphogenesis
NRL DN.V1 UP
DESCARTES FETAL INTESTINE ENS NEURONS
neuromuscular process
DESCARTES FETAL CEREBRUM VASCULAR E
DCA UP.V1 DN
Ras signaling
0
2
4
6
8
10
-log10(P)
