## Supplementary Figure Legends for "Enhancer network remodeling sustains developmental transcriptional programs and reveals a CDK7 vulnerability in therapy resistant medulloblastoma"

**Supplementary Figure 1. AZD1775-resistant growth enhances Hypoxic and chromatin organization pathways. A.** Neurosphere growth assay displays resistant cell growth in the presence of 200nM AZD1775. D425AZDR: concentrations of AZD1775 0-1000nM. **B**. MED411AZDR, concentrations of AZD1775 0-1000nM. N=3. **C**. Gene expression heatmap from resistant MED411 AZDR, parent MED411, and MED411 Abemaciclib. Scale: -10 (green) to 10 (red). N=3. **D**. Venn diagram of the overlapping upregulated genes in both AZD-resistant cell lines. **E.** Gene set enrichment analysis agrees between MED411 and D458 resistant cells. **F**. Gene set enrichment analysis of the overlapping upregulated genes from D458AZDR and MED411AZDr. Performed on Metascape. **G**. D458 Box plot, Log2 Fold Change (AZDR/parental) alignment against Hypoxia (p<1e-4), DNA repair, Chromatin organization (p<1e-4), and Cell cycle (p<1e-4) signatures. **H.** MED411 Box plot, Log2 Fold Change (AZDR/parental) alignment against Hypoxia (p<1e-4), DNA repair, Chromatin organization, and Cell cycle signatures.

**Supplementary Figure 2. CTCF boundary validation and conservation. A.** Boundary distance validation tolerance curve. The tolerance window is plotted against the % Validation (True positive rate). Group 3 MB patient HiC was used as a reference.  **B.** Boundary Conservation Chr 1/2/6/7/18/10. 80%/76% (parent/resistant) at 25Kb and 98%/97% at 250Kb. **C**. Pathway enrichment on broad gain loop set and restricted shared loop set. (†) Genomic clustering artifact.

**Supplementary Figure 3. MYC amplification overwhelms loop biology. A.** H3K27ac depth-matched loop calls. Peak2All, coverage bias correction, Q<0.01, 20 kb-2 Mb. **B.** Mean Loops/replicate in parent compared to resistant. **C.** Loops present in both replicates are referred to as reproducible loops. 8,905 Loops in Parent replicates. 5,762 Loops in Resistant replicates. 33,047 Loops shared in both conditions. **D.** Connectivity degree distribution**. E.** Hyperconnected hubs (>10 Loops); 257 parental vs 268 resistant. **F.** Normalized contacts of hub anchors by condition. **G**. MYC amplicon connectivity parental Loops, top 400 shown. Width=normalized strength. **F**. MYC amplicon connectivity resistant Loops, top 400 shown. Width=normalized strength. **G**. Connectivity change. Log2 contacts (resistant/parental).

**Supplementary Figure 4. Comparison between D458 resistant and parental to Group 3 patient HiC. A.** Bar plot of D458 resistant and parental cell chromosomal coverage with Group 3 patient tumors’ cytogenetic events. **B.** Virtual 4C plots of 5 loci (FRMD1, CXCR4, PFKFB4, TGFBR1, and SLC35F3) show alignment with Group 3 patient tumors. D458 parental vs. AZD-resistant vs. Group 3 Primary tumors. D458 parental (HiChip), blue; D458 AZDR (HiChip), red; UPN1355 (HiC), gray; UPN1433 (HiC), gray dash.

**Supplementary Figure 5. shRNA screen dropout assay identifies CDK7 as an essential target in resistant D458 cells**. **A.** shRNA screen dropout assay in resistant D458. **B.** D458AZDR neurosphere growth assay, DMSO, 200nM AZD1775, or 200nM AZD1775 + THZ1 0.01-2μM. Incucyte proliferation imaged over time. **C.** D425AZDR neurosphere growth assay in untreated, 5 nM THZ1 + increasing concentrations of AZD1775 (50nM-1000nM). **D.** MED411AZDR neurosphere growth assay in untreated, 5 nM THZ1 + increasing concentrations of AZD1775 (50nM-1000nM). **E.** D458 (parental) exposure to increasing concentrations of THZ1 (DMSO-2μM). **F.** Annexin flow assay bar graph, %Annexin V + cells and %Annexin V+, PI + in D458 parent and resistant cells treated with 200nM AZD and 5nM THZ1. **G.** Western blot of D458 and D458 AZDR treated with 200nM AZD, 200nM AZD + 5nM THZ1 for 48 h. **H.** Annexin flow assay bar graph: % Annexin V+ cells and %Annexin V+, PI + in MED411parent and resistant cells treated with 200nM AZD and 5nM THZ1.**I.** Western blot of MED411 and MED411 AZDR treated with 200nM AZD, 200nM AZD + 5nM THZ1 for 48 h.

**Supplementary Figure 6. A.** RNA Pol II at super-enhancer TSS in D458 parent and D458 AZDR + 5nM THZ1. **B.** Gained peaks are near promoters. Minimized or lost peaks are at super-enhancers or distal to the TSS. **C.** Log2 Fold Change of RNA Pol II peak location in resistant +THZ1 compared to parental. The majority of peaks are depleted distal to the promoter. **D.** H3K27ac peak profile. **E.** Venn diagram of overlapping downregulated D458 AZDR + THZ1 with D458 AZDR and MED411 AZDR upregulated genes. **F.** Volcano plot of RNA-seq from D458 AZDR vs D458 AZDR + 10nM THZ1. Log2 Fold Change reported. **G.** Metascape analysis of upregulated genes in THZ1-treated cells and downregulated genes.
