## Supplementary Methods for "Enhancer network remodeling sustains developmental transcriptional programs and reveals a CDK7 vulnerability in therapy resistant medulloblastoma"

**Cell lines**

D425 (RRID: CVCL_1275) and D458 (RRID: CVCL_1161) cell lines were kindly provided by Dr. Darell D. Bigner (Duke University Medical Center, NC). Cells were cultured in DMEM (ThermoFisher) supplemented with 10% FBS (Sigma-Aldrich), 1 mM sodium pyruvate (Gibco), 1× penicillin/streptomycin solution (Cellgro), and 1× L-glutamine (Cellgro). MED411FH were cultured in Neurobasal medium (Sigma, SCM003) containing 2% B-27, 1 μg/ml heparin, 2 mM L-glutamine, 1% penicillin/streptomycin, 25 ng/ml fibroblast growth factor (FGF), and 25 ng/ml epidermal growth factor (EGF) **and** human recombinant LIF (Stemcell Technologies). The D458AZDR and D425AZDR resistant cell lines were grown in the lab and made resistant to the drug by periodically adding 250nM AZD1775 to the media. MED411FH was originally harvested from a large cell anaplastic MB that was molecularly characterized as a Group 3 tumor. All cell lines were cultured at 37 °C with 95% air and 5% CO2. Cell lines were authenticated with STR fingerprinting using the Globalfiler® System (Thermo Fisher Scientific) and processed on an ABI 3500Xl Genetic Analyzer. Mycoplasma testing was conducted with the Venor™ GeM Mycoplasma Detection Kit (Cat# MP0025-1kt, Sigma-Aldrich), both of which were done as recently as.  All cell lines were maintained for a maximum of 20 passages for the duration of experiments.

**Compounds**

THZ1 (Cat #9002215) was purchased from Cayman Chemical and AZD1775 (Cat #955365-80-7) was purchased from MedChem Express. Chemical compounds were diluted in dimethyl sulfoxide (DMSO) to a 10 mM stock concentration. Working concentrations were then diluted in serum-free media.

**Western Blot**

Cells were lysed in RIPA buffer (Pierce, Thermo Fisher Scientific) supplemented with an EDTA-free protease inhibitor (Roche), and protein concentrations were measured using the BCA Protein Assay Kit (Pierce, Thermo Fisher). A total of 30 μg of protein was resolved on a 4-20% gradient SDS-PAGE gel (Bio-Rad). Primary antibodies, including P-ATM, ATM, P-ATR, ATR, PARP, and c-Myc (Cell Signaling Technology), were incubated overnight at 4°C. Secondary antibodies, α-rabbit-HRP 1:2000 Cat#7074 or α-β-Actin-HRP 1:2000 #12262 (Cell Signaling Technology), were exposed for one hour at RT. Blots were developed using Luminata Forte Western HRP (Millipore) and imaged with a Syngene GBox Chemi-SL1.4 gel documentation system. Western blot quantification was performed using ImageJ. Proteins were normalized to loading controls, then compared to DMSO. Phosphoproteins were normalized to total protein/loading control.

**Neurosphere Growth Assay**

D458, D458AZDR, MED411FH & 411 AZDR cells were seeded at a density of 1,000 cells per well in 96-well plates containing neurosphere growth media (Neurobasal medium, B-27+vitamin A, L-glutamine, pen/strep, epidermal growth factor (EGF), and fibroblast growth factor (FGF). AZD1775 was added at increasing concentrations, starting from 0 nM and escalating to 50 nM, 100 nM, 150 nM, 200 nM, 250 nM, 300 nM, 500 nM, 750 nM, and 1 μM. Each cell line was plated in triplicate. For combination treatment, THZ1 was maintained at a fixed concentration of 2.5 nM, while AZD1775 was added at the same increasing concentrations as mentioned above. Media and drug were replaced on day 4. Following drug addition, plates were placed in the IncuCyte S3 Live-Cell Analysis System (Essen BioScience), where real-time images were captured every 24 hours for seven days at 10× magnification. Cell confluence was assessed and quantified using the IncuCyte S3 2019A software (Essen BioScience).

**Extreme limiting dilution assay**

Cells were seeded in a 96-well ultra-low-attachment round-bottom tissue culture plate in serum-free media at 1 cell/well, 10 cells/well, and 100 cells/well. Cells were allowed to grow for 14 days, and then the number of neurospheres in the wells was counted. ELDA software (<http://bioinf.wehi.edu.au/software/elda/>) was used to calculate the comparative self-renewal potential of cells.

**AldeFluor Assay**

D458 cells were treated for 48 hours with AZD1775, a combination of AZD1775 and THZ1 at their IC50 concentrations, and DMSO as a control. After treatment, cells were collected and resuspended at a concentration of 1×10⁶ cells/mL in ALDEFLUOR assay buffer. The cells were incubated with 5 μL of ALDEFLUOR reagent per mL for 60 minutes at 37°C, following the manufacturer’s instructions (STEMCELL Technologies, ALDEFLUOR™ Kit, Cat#01700). To distinguish viable cells, samples were counterstained with Draq5™ (eBioscience™). Flow cytometric analysis was performed using the CytoFLEX Flow Cytometer, with 10,000 events collected per sample. Gating and data analysis were conducted using FlowJo Software.

**Annexin V Assay**

D458 and D458AZDR cells were seeded at a density of 2 × 10^6^ cells and incubated for 48 h. Cells were treated with DMSO, 200nM AZD1775, or the combination AZD + THZ1 (5nM). The cells were harvested and washed with cold PBS, resuspended in 100 Annexin-V binding buffer at a density of 1 x 10^6^ cells/ml containing Annexin-V-FITC conjugate (1:200) (BioVision, Mountain View, CA, USA) and propidium iodide (1:500) (Sigma-Aldrich) for 20 min in the dark. Flow cytometric analysis was performed using the CytoFLEX Flow Cytometer, with 10,000 events collected per sample. Gating and data analysis were conducted using FlowJo Software.

**CUT&RUN**

D458 and D458AZDR cells were exposed to 200nM AZD and THZ1 5nM for 48hrs. 5×10^5^ cells were collected for analysis by CUT&RUN (EpiCypher, CUTANA™, CUT&RUN Kit Version 4 #14–1048) per the manufacturer’s instructions. Antibodies against α-H3K4me3 and IgG controls were validated antibodies from EpiCypher. α-H3K27me3 (Cell Signaling technologies, #9733) and α-H3K27ac (Cell signaling technologies, #8173). The library prep was performed with the CUTANA™ CUT&RUN Library Prep Kit from Epicypher (#14-1001-48s1). Sequencing was performed on a NovaSeq 6000. CUT&RUN-seq reads were aligned to the reference human genome hg38 using BOWTIE (v.2.3.4.1). Aligned reads were stripped of duplicate reads using Sambamba (v.0.6.8). Peaks were called using the program MACS (v2.1.2), with the narrow peak mode using matched input controls and a q-value of 0.00001. Peaks in the blacklisted genomic regions identified by the ENCODE consortium were excluded using bedtools. For downstream analysis and visualization, bamCoverage was used to generate bigwig files, and density maps were produced using IGV tools. Group 3 MB enhancers were defined based on H3K27ac signals. Regions within 1 kb of RefSeq TSS locations and peaks with strong H3K4me3 signals typical of active promoters were subtracted from these signals. Annotation and visualization of the peaks were conducted using ChIPseeker (v3.18). Differentially marked genes were calculated using DiffBind and DESeq2, based on the threshold of FDR  <  0.05 and FC   ≥  2.

**Chromatin Immunoprecipitation**

D458 and D458AZDR cells were exposed to 200nM AZD and THZ1 5nM for 48hrs. Cells were collected at approximately 1 million cells/IP. Cells were washed with 1× PBS, cross-linked with 1% [paraformaldehyde](https://www.sciencedirect.com/topics/pharmacology-toxicology-and-pharmaceutical-science/paraformaldehyde) in PBS at RT, and quenched with 2.5 M glycine. Cells were then washed with ice-cold PBS and lysed in 1mL RIPA buffer (150mM NaCl, 1% v/v Nonidet P-40, 0.5% w/v [deoxycholate](https://www.sciencedirect.com/topics/pharmacology-toxicology-and-pharmaceutical-science/deoxycholic-acid), 0.1% w/v SDS, 50mM [Tris](https://www.sciencedirect.com/topics/pharmacology-toxicology-and-pharmaceutical-science/trometamol) pH 8.0, 5mM EDTA) plus EDTA-free Protease inhibitor (Sigma-Aldrich). Lysates were sonicated using the Diagenode Bioruptor® with 25 cycles of 30s [pulses](https://www.sciencedirect.com/topics/biochemistry-genetics-and-molecular-biology/pulse-rate) and 90s off. Lysates were then cleared by centrifugation at 12800 rpm for 15 min at 4°C. 40 μl of protein A/G [Sepharose](https://www.sciencedirect.com/topics/pharmacology-toxicology-and-pharmaceutical-science/sepharose) beads (Millipore) were added, and the lysate was pre-cleared for 1 hr at 4°C. Protein A/G beads were blocked with 1mg/mL [BSA](https://www.sciencedirect.com/topics/biochemistry-genetics-and-molecular-biology/bovine-serum-albumin). IP was carried out with 5-10 μg of antibody (α-RNA Pol II #ab817, Abcam; α-cMYC #13987; Cell Signaling Technology) rotating overnight at 4°C. Beads were washed 2x with RIPA, 4X with IP wash buffer (100mM TrisHCL pH8.5, 500mM LiCl, 1%v/v Nonidet-P-40, 1% w/v deoxycholic acid), and 2x with TE buffer. Eluted at 65°C with elution buffer (70 mM Tris-HCl, pH 8, 1mM EDTA, 1.5% w/v SDS). The eluate was brought to a final concentration of 200mM NaCl and reverse crosslinked at 65°C. The eluate was treated with [proteinase K](https://www.sciencedirect.com/topics/pharmacology-toxicology-and-pharmaceutical-science/proteinase-k), and DNA was isolated by phenol/chloroform extraction and [ethanol precipitation](https://www.sciencedirect.com/topics/biochemistry-genetics-and-molecular-biology/ethanol-precipitation). ChIP-DNA was quantified using the Qubit® dsDNA High Sensitivity Assay kit (Thermo Fisher).

**ChIP sequencing and analysis**

CUTANA™ CUT&RUN Library Prep Kit from Epicypher (#14-1001-48s1) was used to prepare libraries as per protocol requirements. ChIP-seq libraries were sequenced on the Illumina NovaSeq 6000 platform. 62M-69M reads with high-quality base calls at 90% ≥ Q30 were obtained. Bowtie2 was used to align the 150-bp paired-end sequencing reads to a reference human genome (hg38) downloaded from the UCSC Genome Browser. Unmapped and non-uniquely mapped reads were removed, and PCR duplicate reads were removed using samtools version 1.5. Peaks were called using MACS2 (v2.1.1.20160309)^29^ with default parameters. Peak locations were annotated according to the known genes in hg38, and 3000 bp upstream and downstream of transcription start sites were considered promoter regions using the R/Bioconductor package ChIPseeker.

**Synergy Plot**

Cells were seeded at 1,000 cells/well in 96-well ultra-low-attachment round-bottom tissue culture plates (Corning) and centrifuged to promote neurosphere formation. Neurospheres were then treated with indicated concentrations of AZD1775 and THZ1 and imaged for one week using an IncuCyte S3 Live Cell Analysis System. Neurosphere measurements were then normalized to the control wells and analyzed per Bliss and HSA synergy models using Combenefit software (v2.021).

**shRNA Screen**

A lentiviral shRNA Kinase pool containing 4185 shRNAs (TLH7-51_Hs Kinase_P009, Transomic Technologies) was transduced into D458-sensitive and D458 AZD1775-resistant cells at an MOI of 0.3. Representative coverage of the pool required 27.62μg of genomic DNA collected on day 7 before puromycin selection and on day 18 after puromycin selection.

**Statistical Analyses**

All experiments were performed with at least three independent replications unless indicated. All data were collected in Excel, and GraphPad Prism 8 statistical software was used for analysis. The mean ± SD is graphed. P-values <0.05 were considered significant, where p-value<0.05 (*), p-value<0.01(**), p-value<0.001 (***), p-value<0.0001 (****).

**HiChIP**

CTCF and H3K27ac HiChIP samples were generated for D458 parental and its AZD-resistant derivative, with two biological replicates per condition, using the Arima-HiC+ kit (A101020, Arima Genomics) as per the manufacturer’s protocol. Libraries were prepared with Accel-NGS 2S plus DNA Library kit and Indexing reagents (21024, Swift Biosciences). Sequencing was performed on the Illumina NovaSeq 6000 platform. An independent primary-tumor reference dataset — in situ Hi-C from two Group 3 medulloblastoma patients (UPN1355 and UPN1433), with domain calls at 10-kb resolution from Juicer Arrowhead — was used throughout as an orthogonal validation set against which the cell-line-derived HiChIP domain and boundary calls were tested. Supporting data: H3K27ac ChIP-seq (one library per condition, no spike-in), RNA-seq (three parental, two resistant), and a copy-number segmentation derived from HiChIP coverage in 1 Mb bins. All coordinates are hg38.

| **Sample** | **Condition** | **Replicate** | **Assay / resolution used** |
| --- | --- | --- | --- |
| 458_CTCF_S1 | Parent | 1 | CTCF HiChIP, 25 kb |
| 458_CTCF_1_S1 | Parent | 2 | CTCF HiChIP, 25 kb |
| 458_AZD_CTCF_1_S3 | Resistant (AZD-treated) | 1 | CTCF HiChIP, 25 kb |
| 458_AZD_CTCF_2_S4 | Resistant (AZD-treated) | 2 | CTCF HiChIP, 25 kb |
| 458_H3K27ac_S2 | Parent | 1 | H3K27ac HiChIP, 5kb |
| 458_H3K27ac_S3 | Parent | 2 | H3K27ac HiChIP, 5kb |
| 458_AZDR_H3K27ac_S4 | Resistant | 1 | H3K27ac HiChIP, 5kb |
| 458_AZDR_H3K27ac_S5 | Resistant | 2 | H3K27ac HiChIP, 5kb |
| UPN1355 | Reference (Group 3 MB patient) | — | In situ Hi-C, Arrowhead domains, 10 kb |
| UPN1433 | Reference (Group 3 MB patient) | — | In situ Hi-C, Arrowhead domains, 10 kb |

### **Topologically associating domain (TAD) / contact-domain calling**

#### ***TopDom***

All TopDom results reported here instead use the original published implementation ^30^ [https://CRAN.R-project.org/package=TopDom](https://cran.r-project.org/package=TopDom), run under base R (v4.3.3) with no non-base package dependencies. TopDom was run with window size w = 5 bins (125 kb at 25-kb bin resolution) and statFilter = TRUE (Wilcoxon rank-sum boundary significance test), on ICE-balanced 25-kb matrices exported per chromosome per sample. TopDom was run independently for each of the four samples across all 23 autosomal + X chromosomes (chr1–22, chrX; 92 sample × chromosome runs total), producing domain, boundary-tag, and bin-signal (insulation profile) output files for each. Called domains ranged from 469–876 per chromosome (median domain size 250–370 kb), consistent with typical mammalian TAD scale. Boundary calls (bin-signal rows flagged as a local insulation minimum, local.ext = −1) were pooled per condition as the union across the two replicates; a boundary bin called in both replicates had its insulation signal and boundary p-value averaged across replicates.

#### ***Boundary strength***

Two independent strength/confidence measures were taken directly from the TopDom bin-signal output at each called boundary: (i) the diamond-window insulation signal (mean.cf) and (ii) the TopDom Wilcoxon rank-sum boundary p-value (from statFilter = TRUE), reported as −log₁₀(p). Measures were compared parent vs. resistant overall, and separately for conserved vs. condition-specific boundaries within each condition, using two-sided Mann-Whitney U tests.

### **Loop calling and loop-strength quantification**

CTCF-anchored chromatin loops were called on the ICE-balanced 25-kb matrices using cooltools (v0.7.1) dots(), a Python reimplementation of the HiCCUPS donut-kernel dot-calling method^31^, with the donut/vertical/horizontal/lower-left kernel set recommended by cooltools for 25-kb bins (donut width w = 3, peak p = 1), maximum inter-anchor separation of 2 Mb, default lambda-chunking FDR control (n_lambda_bins = 40, lambda_bin_fdr = 0.1), and default clustering radius (20 kb) for merging adjacent enriched pixels into single loop calls. A per-chromosome, per-sample expected-cis contact-vs-distance profile (cooltools expected_cis) was computed as the input background model for dot calling. Loop calling was run independently per chromosome per sample (chr1–22, chrX; 92 sample × chromosome runs). Per-chromosome loop calls were concatenated to a genome-wide call set per sample. A genome-wide consensus loop set was built as the union of all significant loop calls (exact 25-kb bin-pair match) across all four samples (24,232 consensus loops from 47,664 total per-sample calls). For every consensus loop, an observed/expected enrichment (“loop strength”) was computed independently in each of the four samples as the ICE-balanced contact value at that exact bin pair divided by that sample’s own expected-cis value at the corresponding genomic separation. Per-condition strength was taken as the mean of the two replicate strength values. Consensus loops were further classified as “shared” (called significant in at least one replicate of both conditions), “parent-specific” (called only in parent replicates), or “resistant-specific” (called only in resistant replicates), and strength was compared across these categories and between conditions using a paired (matched-by-loop) two-sided Wilcoxon signed-rank test.

**H3K27ac Loop calling, Insulation, and Boundaries**

Because significance-based loop calling scales with sequencing depth, all libraries were depth-matched before loop calling rather than corrected afterward. Contact matrices were converted from `.hic` to cooler format (hic2cool v0.8.3) at 5 kb resolution and thinned by independent binomial sampling of each pixel to a common total. Five independent downsampling seeds were generated per library. Post-thinning totals were 103.68–103.70 M cis contacts across all four libraries (0.015 % spread). *Loop calling:* FitHiChIP was run independently on each library × seed (20 runs) with identical parameters: 5 kb bins, Peak2ALL mode, peak-to-peak background disabled, coverage-bias correction, FDR < 0.01, and a distance range of 20 kb–2 Mb. A single union H3K27ac peak file was used for every run. Loop counts were reported as the mean ± SD across the five seeds. Seed-to-seed variation was 52–627 loops, 15–350-fold smaller than the differences between replicate libraries, confirming that downsampling noise is negligible relative to library variation. *Fixed loop set and quantification*: Differential analysis used a fixed loop set, with counts extracted across all samples, rather than comparing sets of called loops. A loop entered the union set if it was significant in at least three of five seeds in at least one library, yielding 81,722 loops (80,508 autosomal). Raw contact counts at every union loop were then extracted from every library from FitHiChIP's tested-interaction table. *Connectivity definitions:* Loop connectivity=normalized contact count at a single loop. Anchor connectivity=sum of normalized counts over all loops incident to a 5 kb anchor. E–E community connectivity=anchors were classified as promoter (containing the TSS of an expressed gene) or enhancer (overlapping a union H3K27ac peak, no TSS). For each gene, community connectivity is the mean E–E connectivity of the enhancers it contacts through enhancer–promoter loops. Super-enhancer connectivity=sum of normalized counts over loops with an anchor inside the super-enhancer. All connectivity values were log2-transformed before contrasts were formed. *Insulation and boundaries:* Insulation scores were computed with cooltools from the depth-matched 10 kb matrices at 100 kb and 200 kb window sizes, on unbalanced matrices (`clr_weight_name=None`, `ignore_diags=2`). Boundaries were called at the 95th percentile of pooled boundary strength. Boundary calls and boundary strength were compared between conditions and against both nulls and both within-condition contrasts. Insulation derived from HiChIP is confounded by the H3K27ac distribution. Primary-tumor Hi-C, which carries no such bias, was used to calibrate: the strongest quartile of HiChIP boundaries shows a clear structural insulation dip in patient Hi-C (−0.350 log2), while the weakest quartile shows none (+0.119), compared with ≈0 at random positions. Boundary strength and the patient dip are correlated at ρ = −0.60. Only the upper quartile is therefore interpreted as structural.

**Super-enhancer calling**

Super-enhancers were called from H3K27ac ChIP-seq by a ROSE-equivalent procedure: peaks within 12.5 kb were stitched, ranked by summed fold-enrichment × width, and the cutoff placed at the elbow of the ranked signal curve. This identified 573 parental and 758 resistant super-enhancers (median width 14–18 kb, 4–5 constituent peaks, 27–33% of total signal). A union set of 901 was used for quantification so that connectivity is measured at identical coordinates in both conditions; the 423 super-enhancers called in both conditions were used as a condition-neutral reference where required.

**Primary-tumor reference**

Two Group 3 medulloblastoma primary tumors (UPN1355, UPN1433) with in situ Hi-C (291 M and 356 M contacts, hg19, MAPQ ≥ 30) were used as an external reference. Union loop anchors were lifted hg38 → hg19 (UCSC chain; 99.9 % of anchors lifted, 99.6 % of loops retained after requiring both anchors on the same chromosome with span preserved to within 10 kb, median deviation 0 bp). Contacts were summed over a ±1-bin block around each lifted anchor pair at 5 kb and divided by a per-chromosome distance-decay expectation, giving an observed/expected value on a scale comparable across assays. The two tumors agree at r = 0.80. Only distance-normalized values were used: loops significant in all four HiChIP libraries have markedly higher patient O/E than loops significant in one (+0.156 vs −0.058, p = 6 × 10⁻⁴⁷). Copy number was assessed from Hi-C coverage in 1 Mb bins. Both tumors show isochromosome 17q (17p −0.68/−0.85, 17q +0.77/+0.66) and focal MYC amplification at chr8:128 Mb (hg19), confirming Group 3 identity and validating the coverage-based approach.

**Copy-number handling**

All differential statistics were centered within chromosomes, removing arm- and chromosome-level copy-number effects (the resistant line carries a 1.63-fold gain of chr18 and losses of chr13, chr4, chr9, chr2, and chr5 relative to the parental). The MYC amplicon (chr8:120–140 Mb) was masked throughout. A ~150 kb homozygous-scale loss at chr4:70.05–70.30 Mb was detected from local anchor coverage (−2.4 log2 against a genome-wide baseline of −0.14, with flanking bins normal) and masked. This event is invisible at 1 Mb CNV resolution. For candidate reporting, local copy number was additionally computed at 50 kb resolution from anchor coverage and each candidate flagged if |log2 ratio| > 0.75. *Aggregate association tests*: Standard errors were clustered by gene where a gene contributed multiple loops. Copy number was removed by within-chromosome centering, with within-1 Mb-bin centering and CNV-as-covariate used as sensitivity analyses. *Per-locus reporting*: Per-locus nomination was attempted using a robustness score (|Δ_true| − max(|null₁|,|null₂|)) combined with a requirement for direction-concordant, significant expression change. Applying the same filter to the null contrasts yielded empirical false-discovery rates of 0.3–0.7, depending on which null is used as the reference. Candidate loci are therefore reported as validation targets rather than differential calls.

**Network topology**

Loop networks were built per library with 5 kb anchors as nodes and loops as edges, and edge-subsampled to a common count (20 draws) before computing clustering coefficient, transitivity, component counts and sizes, and degree distributions. *Gene annotation and gene-set analysis:*  Genes were taken from GENCODE v38, all biotypes, with the TSS assigned to its 5 kb bin. Genes were considered expressed where max(control mean, treatment mean) > 1. Analyses were restricted to genes with enhancer-community coverage. Gene sets were tested against a **matched permutation null** (5,000 draws) in which control genes were sampled to match the query set jointly on expression decile and number of partner enhancers. Matching on enhancer count is necessary to distinguish "sits among many enhancers" from "sits among enhancers that contact one another".

### **Statistical analysis**

All statistical testing was performed in Python (v3.11.15) using scipy.stats (v1.17.1) and numpy (v2.4.6). Two-sided Mann-Whitney U tests were used for unpaired distributional comparisons (e.g., boundary strength between conditions or between conserved/condition-specific subsets); two-sided Wilcoxon signed-rank tests were used for paired, matched-by-locus comparisons (e.g., loop strength between conditions at the same consensus loop). Enrichment over the random-position null model was summarized as fold-enrichment (observed rate / null mean) and a z-score relative to the null distribution’s mean and standard deviation across 200 permutations. No multiple-testing correction was applied across tolerance thresholds, chromosomes, or loci, as these were treated as descriptive/exploratory comparisons rather than a single family-wise hypothesis test; p-values below floating-point precision are reported as p < 1 × 10⁻³⁰⁰. True contrast (both parental vs both resistant); the other two mixed conditions are structurally identical null contrasts. Every differential statistic in this work is reported alongside both nulls, computed identically. Null 1 corresponds to the deep-versus-shallow split. Pairing P_S3 with R_S5 and P_S2 with R_S4, and detected independently in loop span, super-enhancer distance, loop strength, insulation, network topology, and loop-class composition. *Within-condition contrasts:* For every comparison, the two same-condition contrasts (P_S2 − P_S3 and R_S5 − R_S4) were computed as an empirical noise floor. *Variance decomposition*: With σ_P and σ_R the per-sample noise standard deviations estimated from the within-condition contrasts (σ = SD(replicate difference)/√2), the expected standard deviation of the between-condition contrast under a true null is σ_expected = √(σ_P²/2 + σ_R²/2) and the true condition-effect standard deviation is σ_true = √(max(σ_observed² − σ_expected², 0)) This yielded σ_true of 0.270, 0.254 and 0.209 log2 at loop, anchor and super-enhancer level (16–21 % typical change), against noise floors two to three times larger.

### **Software and data availability**

| **Tool** | **Version** | **Use** |
| --- | --- | --- |
| Python | 3.11.15 | Analysis environment |
| R | 4.3.3 | TopDom domain calling |
| hic2cool | 0.8.3 | .hic → .cool conversion |
| cooler | 0.10.4 | ICE balancing, matrix access |
| cooltools | 0.7.1 | Expected-cis, HiCCUPS-style dot (loop) calling |
| TopDom | v0.0.2.R | TAD/domain calling |
| pandas | 3.0.5 | Data handling |
| numpy | 2.4.6 | Numerical computation |
| scipy | 1.17.1 | Statistical testing |
| matplotlib | 3.11.1 | Visualization |
| pyliftover | 0.4.1 | Conversion of genomic coordinates |
| FitHiChIP | 11.0 | Loop Caller |
| statsmodels | 0.15.0 | Statistical computations |
| PyDESeq2 | v0.6.0 | Differential expression analysis |

Reference gene annotations were retrieved from the UCSC Genome Browser (hg38, ncbiRefSeq track) via its public REST API. All analysis and plotting scripts and the full numeric result tables underlying every figure referenced here are available on request.
